# Pore blockade as a mutation-agnostic strategy for TRPV4 channelopathies

**DOI:** 10.64898/2026.12.16.774507

**Authors:** Jiawei Wang, Xinrui Zhang, Yi Zhou, Xiaolu Liu, Yongan Xu, Ge Bai, Fan Yang

**Affiliations:** Kidney Disease Center of the First Affiliated Hospital and Department of Biophysics, Zhejiang University School of Medicine, Hangzhou, Zhejiang, 310058, China; Liangzhu Laboratory, Zhejiang University Medical Center, Zhejiang University School of Medicine, Hangzhou, Zhejiang, 311112, China; School of Basic Medical Sciences and Forensic Medicine, Hangzhou Medical College, Hangzhou, Zhejiang, 310059, China; Department of Emergency Medicine, the Second Affiliated Hospital & Institute of Emergency Medicine, Zhejiang University School of Medicine, Hangzhou 310009, China; Department of Neurobiology of The Second Affiliated Hospital and School of Brain Science and Brain Medicine, Zhejiang University School of Medicine, Hangzhou, 310058, China

## Abstract

TRPV4 point mutations scattered across the channel cause skeletal dysplasia and peripheral neuropathies, but their functional and structural consequences remain poorly understood. Here, single-channel recordings reveal constitutive gain of function (GoF) in fifteen variants spanning four structural regions. Cryo-electron microscopy uncovers distinct mutant conformations, including C4-to-C2 symmetry breaking with or without pore dilation. As symmetry breaking likely distorts the peripheral allosteric sites, we targeted the pore directly to inhibit all such GoF mutants. Structure-guided screening of >20 million compounds identified STL321971, a subtype-selective pore blocker that inhibits all tested mutants and partially restores tetrameric symmetry in one mutant. STL321971 reduces mutation-induced cytotoxicity, prolongs survival in neonatal mice with AAV-mediated TRPV4-R269H expression, and attenuates lipopolysaccharide-induced lung injury. These findings identify the pore as a shared inhibitory site across structurally diverse gain-of-function variants and support pore blockade as a strategy for TRPV4 channelopathies.

## INTRODUCTION

The transient receptor potential vanilloid 4 (TRPV4) channel is a polymodal cation channel that transduces osmotic, mechanical and lipid signals across epithelial, endothelial, neuronal and skeletal tissues^1–3^. Missense mutations in TRPV4 have been linked to a broad spectrum of autosomal dominant channelopathies ranging from skeletal dysplasias to Charcot–Marie–Tooth neuropathies^4–6^. Although numerous disease-associated variants have been identified through genetic studies, the functional consequences of most remain uncharacterized—as a recent systematic evaluation of 30 TRPV4 variants demonstrated, the pathogenicity of the vast majority of sequencing-detected variants is unclear^7^. While the best-studied pathogenic mutations, primarily within the ankyrin repeat domain, confer gain of function with increased basal channel activity^8,9^, variants at other domain positions show normal or reduced activity, and loss-of-function mutations have also been reported in TRPV4-linked disease^7,10^. More fundamentally, how any of these mutations alter channel structure to cause disease is unknown, as structural studies have been focused on wild-type and ligand-bound states^11–13^.

This knowledge gap also has limited therapeutic developments. No molecule targeting TRPV4 has been clinically approved. TRPV4 antagonists developed to date, including the clinical-stage compound GSK2798745, act at allosteric sites within the transmembrane domain whose structural integrity may be compromised by the very mutations they are intended to treat^14–16^. Direct pore blockade would in principle circumvent this vulnerability, as physical occlusion of the ion pathway should suppress current regardless of conformational changes elsewhere in the channel. Yet pore-targeting blockers such as ruthenium red are notoriously nonselective, inhibiting a wide array of TRP channels and other cation channels. Therefore, whether selective pore blockade is structurally and pharmacologically viable for TRPV4 has not been established^17^.

Here we systematically characterize fifteen disease-associated TRPV4 point mutations located at different domains by single-channel recording, observing that they uniformly confer a gain of function phenotype. Furthermore, cryo-EM structures of several such mutants reveal C4-to-C2 tetrameric symmetry breaking and pore dilation in the mutants. Through AI-augmented virtual screening of over 20 million compounds, we identified STL321971 as a selective TRPV4 pore blocker that binds at the S6 gate, inhibits all tested gain-of-function mutants with a uniform IC of approximately 3 μM, protects against mutation-driven cytotoxicity, attenuates lipopolysaccharide-induced acute lung injury in mice, and suppresses IL-6, TNF-α, and IL-1β secretion in LPS-stimulated immortalized human alveolar type II epithelial cells in a concentration-dependent manner. These findings delineate pore dilation and symmetry breaking as orthogonal gating transitions and establish the pore as a mutation-agnostic inhibitory site for TRPV4 channelopathies.

## RESULTS

### Disease-associated TRPV4 mutations confer gain of function but produce distinct symmetry outcomes

To systematically assess the functional consequences of disease-associated TRPV4 mutations, we selected fifteen missense variants spanning the ankyrin repeat domain (R232C, Q239H, R269H, R315W, R316C, I331F), the intracellular linker (R400Q, K407E), and the transmembrane domains (Y591C, Y602C, V693M, L709M) and C-terminal regions (C777Y, R775K, P799L). These mutations are associated with skeletal dysplasias, Charcot–Marie–Tooth neuropathies, and related channelopathies, spanning multiple organ systems as illustrated in the disease mapping schematic (**Fig. 1b**). Seven of these variants (R232C, R269H, R315W, R316C, I331F, Y602C and P799L) have been previously reported to increase basal channel activity^4,6,8,18^, whereas the remaining eight, to our knowledge, have not been functionally characterized. Single-channel recordings in cell-attached patches revealed that all fifteen mutants displayed constitutive channel openings with markedly elevated open probability compared to wild-type TRPV4, which showed only rare, brief openings under identical conditions (**Fig. 1a,c**). These results are consistent with all prior functional reports on these variants and establish gain of function as a unifying electrophysiological feature of this structurally diverse mutation set.

**Fig. 1.**
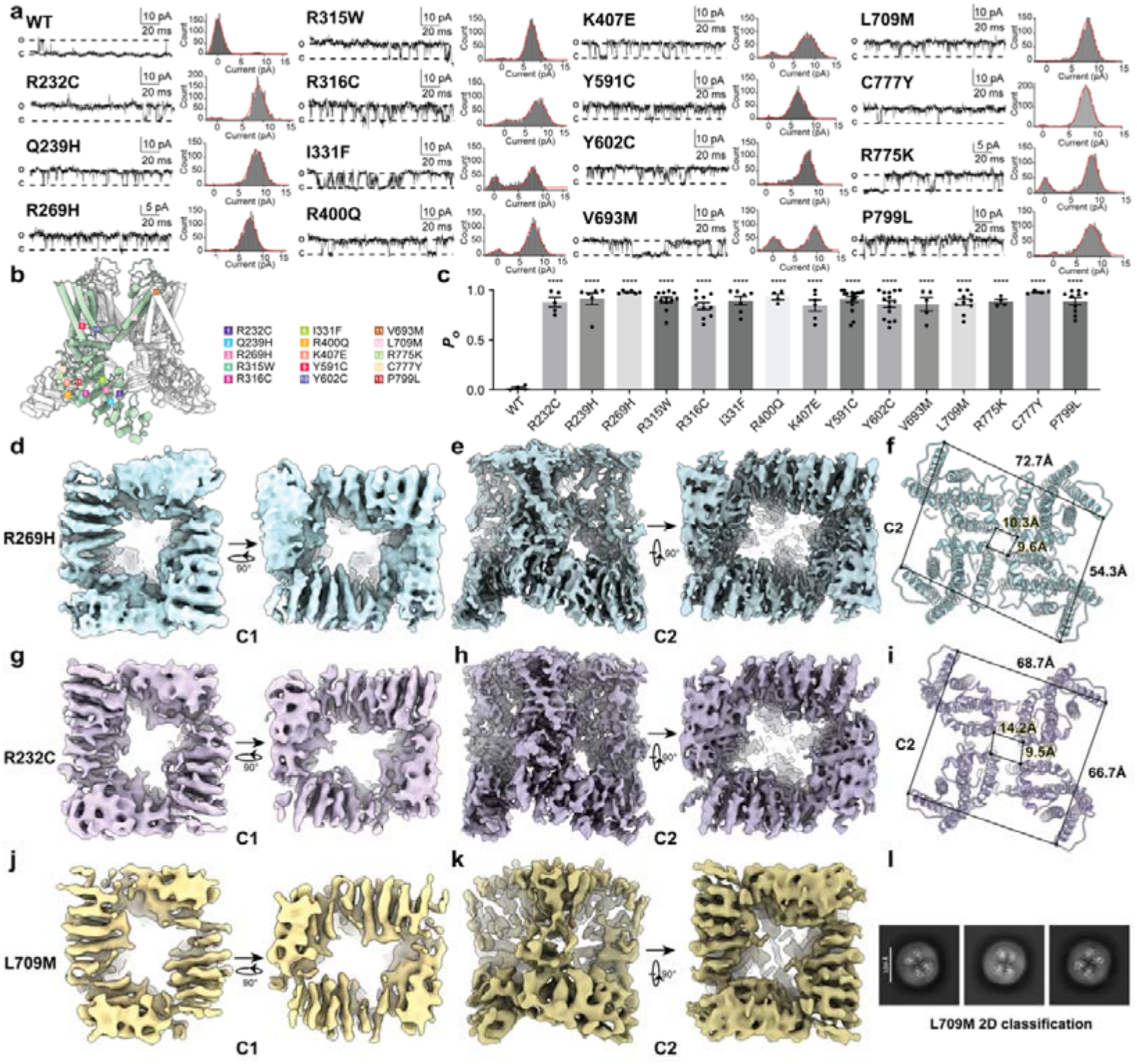
Disease-associated TRPV4 mutations uniformly confer gain of function and induce C4-to-C2 symmetry breaking. **a**, Representative cell-attached single-channel recordings (left) and corresponding amplitude histograms (right) for wild-type TRPV4 and all fifteen disease-associated mutants. Dashed lines indicate the closed (c) and open (o) states. Gaussian fits are shown in red. **b,** Ribbon representation of TRPV4 (PDB 8J1D) with the fifteen disease-associated mutations studied here mapped as colored spheres. **c,** Single-channel open probability (*P_o_*) of WT TRPV4 and the 15 mutants, quantified from cell-attached recordings as in (a). Each data point represents an individual patch; bars show mean ± s.e.m. (n = 4-16 patches per construct). *\*\*P* < 0.01, *\*\*\*P* < 0.001, *\*\*\*\*P* < 0.0001 versus WT (one-way ANOVA with Dunnett’s test). **d,** Cryo-EM density map of R269H reconstructed without imposed symmetry (C1), shown in bottom view. **e,** Cryo-EM density map of R269H reconstructed with C2 symmetry imposed, shown in side view (left) and bottom view (right). **f,** Top view of the R269H atomic model (viewed from the extracellular side), showing C2 symmetry with principal pore diameters of 10.3 and 9.6 Å at the selectivity filter and overall transmembrane domain dimensions of 72.7 × 54.3 Å. **g,** Cryo-EM density map of R232C reconstructed without imposed symmetry (C1), shown in bottom view. **h,** Cryo-EM density map of R232C reconstructed with C2 symmetry imposed, shown in side view (left) and bottom view (right). **i,** Top view of the R232C atomic model, showing C2 symmetry with principal pore diameters of 14.2 and 9.5 Å and overall transmembrane domain dimensions of 68.7 × 66.7 Å. **j,** Low-resolution cryo-EM density map of L709M reconstructed without imposed symmetry (C1), shown in bottom view. **k,** Cryo-EM density map of L709M reconstructed with C2 symmetry imposed, shown in side view (left) and bottom view (right). **l,** Representative 2D class averages of L709M particles from cryoSPARC, showing bottem-view classes with distinct C2-like symmetry profiles. Scale bar, 100 Å.

We next asked whether gain of function is associated with a common structural alteration. Because the fifteen mutations span distinct structural domains, we selected four representative variants for cryo-EM analysis: R269H and R232C from the ankyrin repeat domain, L709M from the S6 transmembrane domain, and R400Q from the intracellular linker—regions that harbor the majority of known pathogenic mutations. Both R269H and R232C adopted a C2 (rhomboid) symmetry in which two diagonally opposed subunits undergo coordinated rearrangement, producing an asymmetric pore cross-section with markedly altered dimensions (**Fig. 1d–i**). Importantly, ab initio reconstruction and heterogeneous refinement were performed without imposed symmetry (C1), and the resulting classes already exhibited a rhomboid profile with C2 symmetry (*Extended Data Fig. 2* & *Extended Data Fig. 3*). Non-uniform refinement in C1 preserved this rhomboid geometry in the final maps (**Fig. 1d,g,j**), confirming that symmetry breaking is intrinsic to the mutant channels rather than imposed during data processing; maps refined by non-uniform refinement with C2 symmetry imposed are shown for comparison (**Fig. 1e,h,k**). Final atomic models were built into the C2-refined maps with a higher-resolution. After model building, the R269H pore showed principal pore diameters of 10.3 Å and 9.6 Å at the selectivity filter level, with overall transmembrane domain dimensions of 72.7 Å × 54.3 Å. R232C showed a similar C2 transition with principal pore diameters of 14.2 Å and 9.5 Å at the selectivity filter level, and overall transmembrane domain dimensions of 68.7 Å × 66.7 Å. As a quantitative measure of fourfold symmetry, inter-protomer Cα–Cα distances at fixed anchor residues were measured for all structures at three levels—the ankyrin repeat domain (ARD), the pore (M718) and the transmembrane domain (TMD)—yielding aspect ratios of 0.94, 0.76 and 0.75 for R269H and 0.95, 0.75 and 0.97 for R232C, respectively, versus 0.99–1.00 at all three levels for the C4-symmetric R400Q (Tables S4–S6). Both mutants were thus most asymmetric at the pore level, with the distortion extending through the TMD in R269H but largely attenuated at the TMD in R232C.

Moreover, pore radius calculations using the HOLE program corroborated these structural distinctions: R269H displays a downward displacement of the principal constriction to V722 without enlargement of the pore cavity; however, R232C shows complete absence of the M718 constriction and a substantially enlarged pore lumen, consistent with a constitutively dilated gate (*Extended Data Fig. 1*). In contrast, R400Q retained a closed pore with canonical C4 symmetry, closely resembling the apo wild-type state (*Extended Data Fig. 1* & *Extended Data Fig. 4*), suggesting that this linker mutation lowers the energetic barrier to gating transitions without altering the resting-state architecture. As a membrane-mimetic control, we additionally determined the structure of wild-type TRPV4 reconstituted in nanodiscs under conditions matched to the R269H and LPA 18:1 datasets; the C1 reconstruction retained the canonical C4 architecture (Extended Data Fig. 1a), indicating that the rhomboid geometry of the mutant and agonist-bound channels is not an artifact of the nanodisc environment. These results reveal three structurally distinct paths to increased channel activity: gain of function without detectable structural change in the resting state (R400Q), C2 symmetry breaking alone (R269H), or C2 symmetry breaking combined with pore dilation (R232C).

Notably, the L709M mutation within the S6 helix—the pore-lining element that forms the inner gate—rather than in the ankyrin repeat domain also showed a C2 symmetry, demonstrating that C4-to-C2 symmetry breaking can be triggered by a mutation at the pore itself. This is particularly striking because it indicates that local perturbation of the S6 gate is sufficient to propagate a global quaternary rearrangement across the entire tetramer. A low-resolution cryo-EM reconstruction of L709M (6.01 Å) revealed a visibly asymmetric, rhomboid outline characteristic of C2 symmetry, apparent both without and with imposed C2 symmetry (**Fig. 1j,k**), and 2D class averages further confirmed this assignment, with bottem-view classes uniformly displaying the elongated rhomboid profile diagnostic of C2 (**Fig. 1l**).

Together, these results establish that C4-to-C2 tetrameric symmetry breaking is not limited to ankyrin repeat domain mutations but represents a broadly accessible conformational response that can be triggered by mutations across structurally distinct regions of TRPV4, including the pore-lining S6 helix itself.

### LPA 18:1 induces disease-like symmetry breaking

The observation that disease mutations can break C4 symmetry raised the question of whether this transition is specific to pathological states or reflects an intrinsic feature of channel gating. To address this, we determined the cryo-EM structure of wild-type TRPV4 incubated with the endogenous lipid agonist LPA 18:1. Although we did not resolve density attributable to the LPA 18:1 molecule itself—possibly because of its flexible acyl chain or low occupancy—the channel adopted C2 symmetry, evident even in the map obtained by non-uniform refinement without imposed symmetry (**Fig. 2a**), with pore dimensions (13.7 × 8.8 Å) and an overall transmembrane domain geometry (70.2 × 52.0 Å) closely resembling those of the R269H and R232C mutants (**Fig. 2a-c** & *Extended Data Fig. 5*). This finding establishes C4-to-C2 symmetry breaking as an intrinsic activation-associated conformational change of TRPV4 that pathogenic mutations constitutively engage, rather than a novel pathological conformation.

**Fig. 2.**
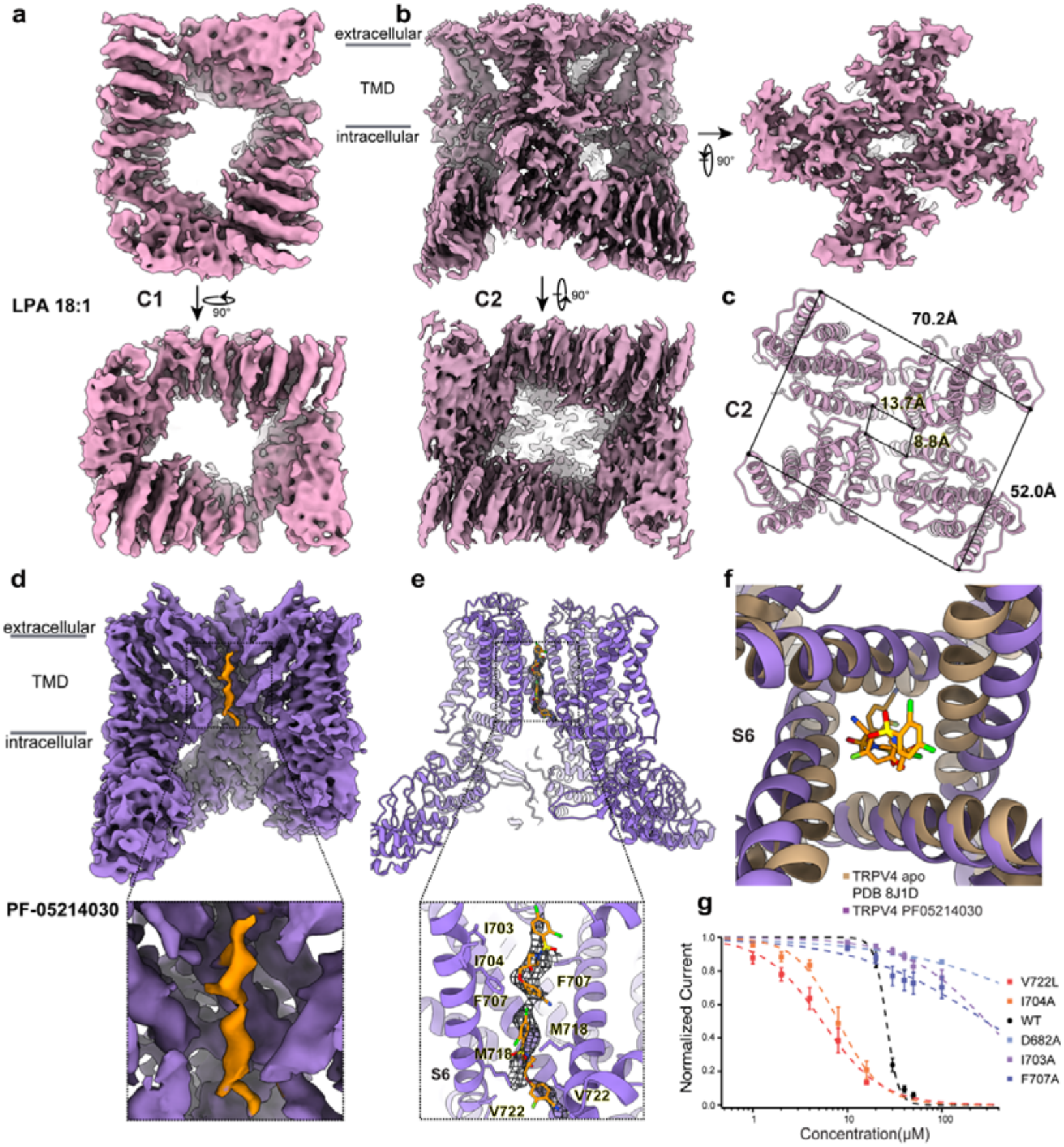
LPA 18:1 induces C2 symmetry in wild-type TRPV4; PF-05214030 binds as two molecules within the pore. **a**, Cryo-EM density map of wild-type (WT) TRPV4 incubated with lysophosphatidic acid 18:1 (LPA 18:1), reconstructed without imposed symmetry (C1) and shown in bottom view (top; viewed from the intracellular side) and side view (bottom). The C1 map exhibits pronounced C2-like features, indicating that symmetry breaking is intrinsic to the LPA-bound channel rather than imposed during reconstruction. **b,** Cryo-EM density map of the same sample reconstructed with C2 symmetry imposed, shown in side view (left; extracellular and intracellular membrane boundaries and the transmembrane domain (TMD) indicated), top view (upper right; viewed from the extracellular side), and bottom view (bottom). **c**, Top view of the LPA 18:1–bound TRPV4 atomic model, showing C2 symmetry with principal pore diameters of 13.7 and 8.8 Å at the selectivity filter and overall transmembrane domain dimensions of 70.2 × 52.0 Å. **d,** Cryo-EM density map of TRPV4 in complex with PF-05214030, shown in side view, with the bipartite pore density (orange) highlighted in the inset. **e,** Atomic model of the pore region with two PF-05214030 molecules (orange sticks) fitted in a head-to-tail configuration, surrounded by pore-lining residues I703, I704, F707, M718, and V722; gray mesh represents the cryo-EM density. **f,** Superposition of TRPV4–PF-05214030 (purple) with the apo structure (PDB ID: 8J1D; tan), highlighting S6 helix displacement upon compound binding. **g,** Concentration–response curves for PF-05214030 inhibition of WT TRPV4 and the indicated point mutants. D682A, I703A, and F707A shift the curve rightward, consistent with disruption of the binding pocket; V722L and I704A shift the curve leftward, indicating enhanced compound accommodation. Data are mean ± s.e.m.; n = 6 independent experiments per construct, except I703A and F707A (n = 5).

### PF-05214030 validates pore blockade

Because symmetry breaking distorts the peripheral transmembrane domain architecture, we reasoned that allosteric binding sites residing within this region might be disrupted in the C2 state. We therefore examined an alternative inhibitory strategy: direct pore occlusion. We determined the cryo-EM structure of TRPV4 in complex with PF-05214030, a known antagonist whose binding site had not been structurally defined. The structure revealed an elongated, bipartite density within the central pore cavity, directly below the selectivity filter, which could be unambiguously fit by two PF-05214030 molecules arranged in a head-to-tail configuration and coordinated by pore-lining residues including I703, I704, F707, M718, and V722 (**Fig. 2d,e** & *Extended Data Fig. 6*). Superposition with the apo structure revealed an outward displacement of the S6 helices upon PF-05214030 binding, indicating that the two molecules wedge open the inner gate to accommodate binding within the pore lumen (**Fig. 2f**). Mutagenesis corroborated this binding mode: D682A, I703A, and F707A each produced a rightward shift in the concentration–response curve, consistent with disruption of the binding pocket, whereas V722L and I704A produced leftward shifts, suggesting that the substitutions at these positions alter the local geometry of the binding pocket in a manner that enhances compound affinity, likely through repositioning of neighboring pore-lining residues (**Fig. 2g** & *Extended Data Fig. 7a–f*). All-atom molecular dynamics simulations further supported this binding mode: the two PF-05214030 molecules remained in the pore and retained the head-to-tail, gate-occluding arrangement over three independent 100-ns trajectories (Extended Data Fig. 7h,i). Fitted IC50 and Hill slope values for all constructs are provided in Table S3. These results validate pore blockade as a structurally viable inhibitory mechanism for TRPV4, reveal an unexpected cooperative binding mode, and provide a template for the development of new pore-targeting compounds with improved pharmacological properties.

### AI-augmented virtual screening identifies STL321971 as a selective TRPV4 pore blocker

Using the PF-05214030 pore binding site as a structural template, we performed ultra-high-throughput virtual screening against the Enamine REAL compound library (>20 million compounds), followed by rescoring with the Uni-Mol deep learning model (**Fig. 3a**). This pipeline yielded about 30 candidate molecules, which were purchased and evaluated by whole-cell patch-clamp electrophysiology on TRPV4-expressing cells activated by the agonist GSK1016790A.

**Fig. 3.**
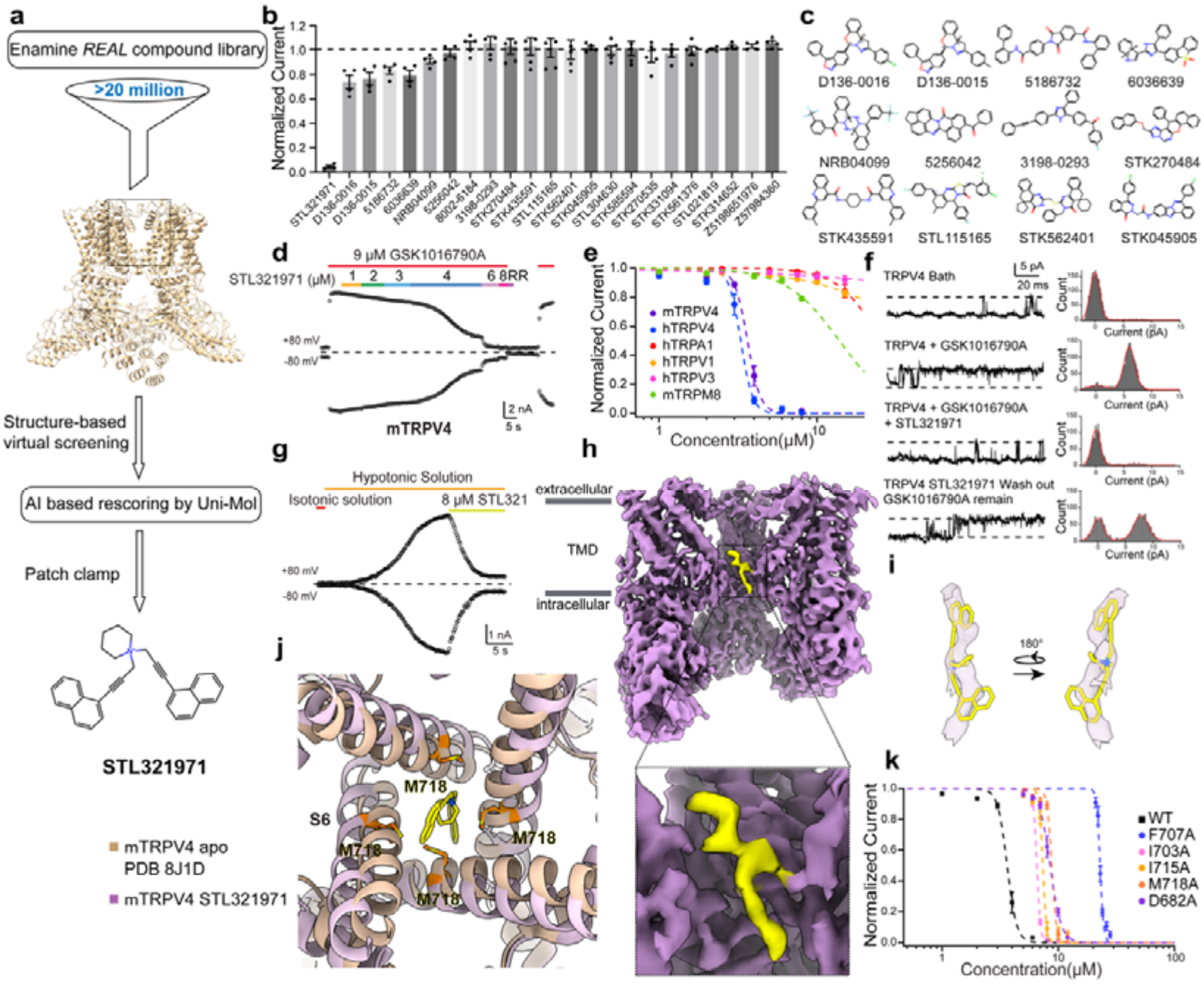
AI-augmented virtual screening identifies STL321971 as a selective TRPV4 pore blocker. **a**, Schematic of the discovery pipeline. The Enamine REAL library (>20 million compounds) was subjected to structure-based virtual screening against the TRPV4 pore, followed by AI-based rescoring with Uni-Mol and patch-clamp validation, yielding STL321971. The chemical structure of STL321971 is shown. **b,** Normalized whole-cell currents of TRPV4-expressing cells in the presence of screening hits at 10 μM. STL321971 (leftmost bar) shows near-complete inhibition. Data are mean ± s.e.m. **c,** Chemical structures of representative active hits from the primary screen. **d,** Representative whole-cell current trace of mTRPV4 activated by GSK1016790A (9 μM), followed by inhibition with stepwise increasing concentrations of STL321971 (1–8 μM). Ruthenium red (RR) was then applied to block the residual current, confirming that the cell remained intact throughout the recording. After washout of all compounds, re-application of GSK1016790A re-activated the current, demonstrating that STL321971 inhibition is reversible. Currents at +80 and −80 mV were extracted from voltage ramps (−80 to +80 mV). **e,** Concentration–response curves for STL321971 inhibition of mTRPV4, hTRPV4, hTRPA1, hTRPV1, hTRPV3, and mTRPM8, demonstrating selectivity for TRPV4. Data are mean ± s.e.m. n = 6 (mTRPV4), 3 (hTRPV4), 3 (hTRPA1), 4 (hTRPV1), 6 (hTRPV3), and 3 (mTRPM8) independent experiments per channel. **f,** Representative cell-attached single-channel recordings (left) and amplitude histograms (right) of TRPV4 under bath solution, GSK1016790A activation, co-application of STL321971, and after washout. Dashed lines indicate closed (c) and open (o) states; Gaussian fits in red. **g,** Whole-cell current trace of mTRPV4 activated by hypotonic solution and inhibited by 8 μM STL321971, demonstrating inhibition of physiologically evoked currents. **h,** Cryo-EM density map of TRPV4–STL321971 in side view with STL321971 density (yellow) shown in the pore; inset shows the isolated compound density at higher magnification. **i,** Two orthogonal views of the STL321971 density (yellow) with fitted atomic model, rotated 180°. **j,** Atomic model of the S6 gate region showing STL321971 (yellow sticks) contacting M718 of diagonally opposed subunits (orange); the modeled pose represents one of several symmetry-equivalent orientations averaged in the density. The apo structure (tan) is superimposed to illustrate outward S6 displacement upon binding. **k,** Concentration–response curves for STL321971 inhibition of wild-type TRPV4 and the indicated S6 mutants. F707A, I703A, I715A, M718A, and D682A shift the curve rightward, delineating the binding pocket. Data are mean ± s.e.m.; n = 6 (WT), 3 (I703A), 5 (D682A), 3 (F707A), 5 (I715A), and 6 (M718A) independent experiments per construct.

Among the tested compounds, STL321971 emerged as the most potent hit, nearly abolishing TRPV4 current at 10 μM, whereas many other candidates showed partial or no inhibition (**Fig. 3b**). STL321971 is a quaternary ammonium compound comprising a piperidinium core bearing two 3-(naphthalen-1-yl)prop-2-yn-1-yl arms (**Fig. 3a**, inset). Chemical structures of representative active hits from the screen are shown in **Fig. 3c**. Additional hit structures identified by the screen are shown in Extended Data Fig. 7g. In whole-cell recordings, STL321971 inhibited GSK1016790A-activated current in a stepwise, concentration-dependent manner (1–8 μM); subsequent application of ruthenium red fully blocked the residual current, confirming that the cell remained intact, and after washout of all compounds the current could be re-activated by GSK1016790A, demonstrating reversible inhibition (**Fig. 3d**). Critically, STL321971 exhibited marked subtype selectivity: at a saturating concentration of 10 μM, inhibition of hTRPA1, hTRPV1, hTRPV3, and mTRPM8 was substantially lower than for TRPV4, overcoming a long-standing limitation of pore-blocking compounds (**Fig. 3e**). STL321971 also showed no significant inhibition of the cardiac ion channels Nav1.5 or hERG at 8 μM, supporting a favorable cardiac safety profile (*Extended Data Fig. 9h,i*).

Single-channel recordings confirmed that STL321971 reduced channel open probability without altering unitary conductance, consistent with a pore-blocking mechanism rather than an allosteric effect on gating (**Fig. 3f** & *Extended Data Fig. 9*). The effect was reversible upon washout. To test whether inhibition depended on the activation stimulus, we activated TRPV4 with hypotonic solution—a physiologically relevant mechanical stimulus—and found that STL321971 suppressed hypotonicity-evoked current with similar efficacy (**Fig. 3g**), demonstrating activation mode-independent inhibition.

The cryo-EM structure of the TRPV4–STL321971 complex revealed that the compound binds within the pore at the S6 gate, lodging between the four converging S6 helices and physically occluding the ion conduction pathway (**Fig. 3h,i** & *Extended Data Fig. 8*). The STL321971 density is centered on the pore axis at the level of M718, with the two naphthalene arms of the compound extending toward M718 of diagonally opposed subunits (**Fig. 3j**). Because the binding site lies on the fourfold pseudosymmetry axis of the pore, this density likely represents an average of symmetry-related binding orientations. Consistent with M718 forming the primary contact, the M718A substitution produced a pronounced rightward shift in the concentration–response curve (**Fig. 3k**). STL321971 binding caused a modest outward displacement of the S6 gate relative to the apo structure (**Fig. 3j**). Unlike PF-05214030, which occupies the pore as two stacked molecules, STL321971 binds as a single molecule at a slightly lower position within the pore cavity, with its polycyclic scaffold nestled within the hydrophobic gate. Superposition with the apo structure confirmed that the overall channel architecture is preserved, with local rearrangements confined to the immediate vicinity of the gate. Site-directed mutagenesis corroborated the binding mode: F707A, I703A, I715A, M718A, and D682A each produced a rightward shift in the concentration–response curve, confirming that these residues form the core binding pocket (**Fig. 3k**).

### STL321971 is a pan-mutant-selective blocker that inhibits diverse gain-of-function mutants and rescues mutation-induced cell death

A central prediction of our framework is that a pore blocker should be equally effective against all gain-of-function mutants, regardless of whether they preserve C4 symmetry or adopt C2, because physical occlusion of the ion pathway is independent of quaternary structural changes. To test this, we recorded single-channel activity from twelve disease mutants in the presence or absence of STL321971 at saturating concentration (6 μM). In every case, STL321971 markedly reduced open probability. Results for all twelve representative mutants are shown in **Fig. 4a–m**.

**Fig. 4.**
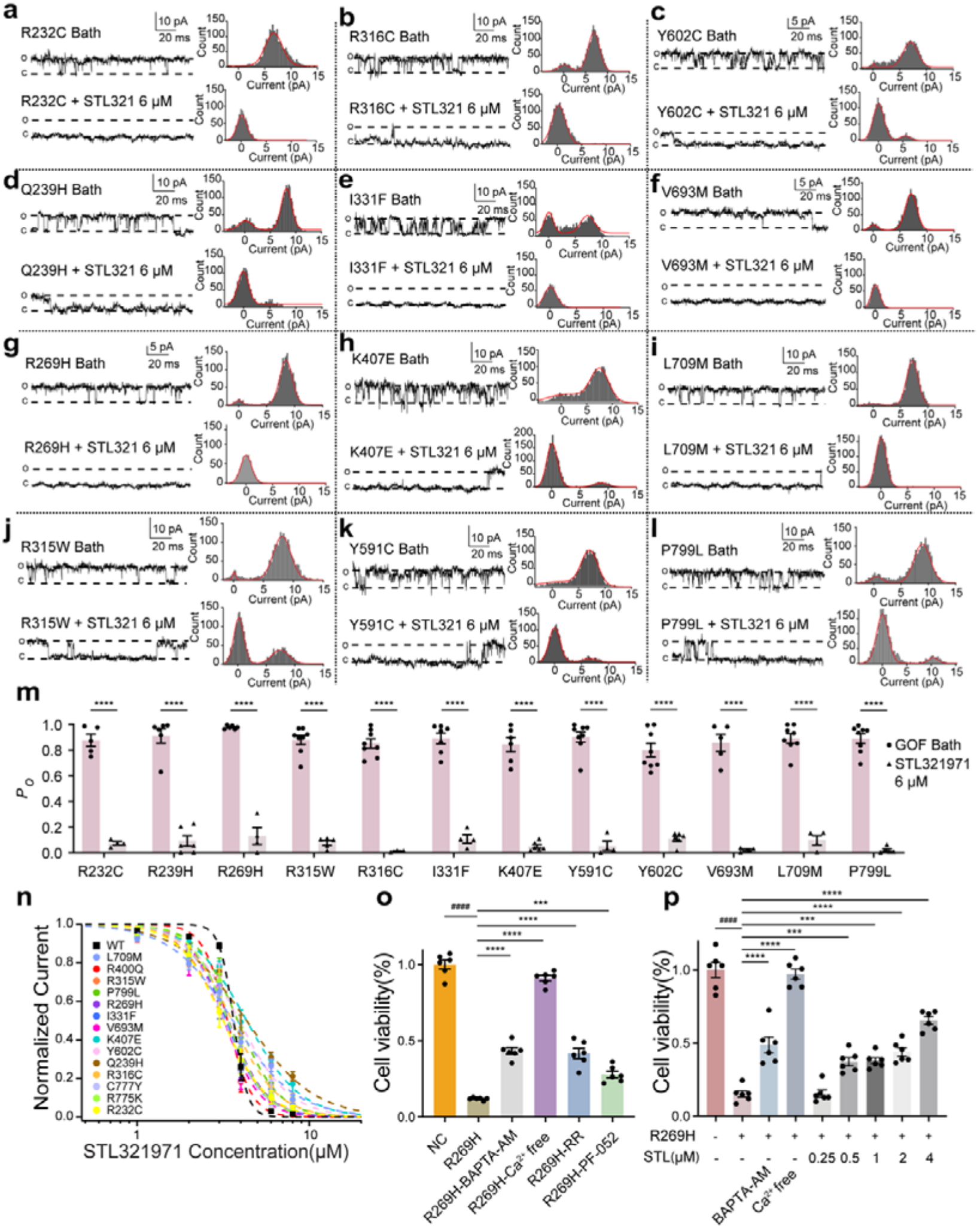
STL321971 broadly inhibits gain-of-function mutants and rescues mutation-induced cell death. **a–l**, Representative cell-attached single-channel recordings (left) and corresponding amplitude histograms (right) for twelve disease-associated TRPV4 mutants: R232C **(a)**, R316C **(b)**, Y602C **(c)**, Q239H **(d)**, I331F **(e)**, V693M **(f)**, R269H **(g)**, K407E **(h)**, L709M **(i)**, R315W **(j)**, Y591C **(k)**, and P799L **(l)**. Each mutant is shown under bath solution (top) and in the presence of STL321971 (6 μM, bottom). Dashed lines indicate the closed (c) and open (o) states; Gaussian fits are shown in red. **m,** Single-channel open probability (*P_o_*) of the 12 mutants in bath solution and in the presence of STL321971 (6 μM), quantified from recordings as in (a)–(l). Each data point represents an individual patch; bars show mean ± s.e.m. (n = 3-8 patches per condition). *\*\*\*\*P* < 0.0001 (two-tailed Student’s t test). STL321971 nearly abolished channel activity in all 12 mutants. **n,** Whole-cell concentration–response curves for STL321971 inhibition of wild-type TRPV4 and the tested disease mutants. IC_50_ values cluster around 3 μM regardless of mutation identity or structural domain. Data are mean ± s.e.m.; n = 5 (WT, Y602C, R269H), 4 (R400Q, R315W, R232C, P799L, L709M), 3 (Q239H, R316C, I331F, K407E, V693M, C777Y, R775K) independent recordings per construct. **o,** Cell viability of R269H-expressing cells under the indicated conditions. BAPTA-AM, Ca²⁺-free medium, ruthenium red (RR), and PF-05214030 each rescue R269H-induced cell death. *^####^P* < 0.0001 versus NC; *\*\*\*P* < 0.001; *\*\*\*\*P* < 0.0001 versus R269H. Data are mean ± s.e.m. n = 6 independent experiments per construct. **p,** Concentration-dependent rescue of R269H-induced cell death by STL321971 (0.25–4 μM), with maximal protection at 4 μM. BAPTA-AM and Ca²⁺-free medium are shown as reference controls. *^####^P* < 0.0001 versus NC; *\*\*\*P* < 0.001; *\*\*\*\*P* < 0.0001 versus R269H alone. Data are mean ± s.e.m. n = 6 independent experiments per construct.

We then measured whole-cell concentration–response curves for STL321971 across fourteen of the fifteen mutants— including L709M, the mutation closest to the proposed binding site— and wild-type TRPV4; Y591C was excluded because its expression level was insufficient for reliable recording. The IC values clustered tightly around 3 μM with no significant dependence on mutation identity or structural domain, confirming that pore blockade is insensitive to the conformational changes induced by disease mutations (Fig. 4n; fitted parameters in Table S3). The concentration–response relations were notably steep (Hill slopes 3.4–30; Table S3); because the structure shows a single STL321971 molecule occluding the S6 gate, we do not interpret these slopes as a literal count of bound molecules, but as reflecting state-dependent block and coupling between gate occupancy and the quaternary symmetry equilibrium.

To assess whether this pharmacological profile translates to cellular protection, we expressed the gain-of-function mutant R269H in cells and measured viability. R269H expression caused substantial cell death due to constitutive calcium influx, which was rescued by the calcium chelator BAPTA-AM or by removal of extracellular calcium, confirming a calcium-dependent cytotoxic mechanism (**Fig. 4o**). The pore blockers ruthenium red and PF-05214030 each rescued cell viability in a manner comparable to BAPTA-AM.

STL321971 rescued R269H-induced cell death in a concentration-dependent manner across the range of 0.25–4 μM, with maximal rescue achieved at 4 μM, comparable to the effect of BAPTA-AM (**Fig. 4p**).

### STL321971 restores near-C4 symmetry in the C2-symmetric R232C mutant while maintaining pore blockade

To understand how STL321971 acts on a C2-symmetric disease mutant, we determined the cryo-EM structure of the R232C–STL321971 complex. The structure revealed two key findings. First, clear density for STL321971 was resolved at the S6 gate, in a pose closely superimposable with that observed in the wild-type complex, and the compound occupied the same axial position at the S6 gate, surrounded by pore-lining residues including L711, L714, I715, M718, and V722 (**Fig. 5a,b** & *Extended Data Fig. 10*). As in the wild-type complex, the pose represents one of several symmetry-equivalent orientations averaged in the density. Second, and unexpectedly, STL321971 binding partially restored tetrameric symmetry in the R232C mutant: the transmembrane domain adopted a more symmetric arrangement compared to the apo C2 state, with overall dimensions of 69.3 Å × 68.9 Å approaching but not reaching C4 (**Fig. 5g,h**). Consistent with this partial recovery, the ARD and TMD aspect ratios increased to 0.99 in the STL321971-bound complex, from 0.95 and 0.97 in apo R232C, respectively (Tables S4 and S6), whereas the pore-level ratio recovered only partially, from 0.75 to 0.93 (Table S5). Accordingly, the selectivity filter region retained residual C2 asymmetry, with principal pore diameters of 14.3 Å and 11.8 Å analogous to those in the apo R269H and apo R232C structures (Fig. 5h). This symmetry restoration was not imposed during data processing, as all refinement steps were performed in C1 (**Fig. 5g,h**).

**Fig. 5.**
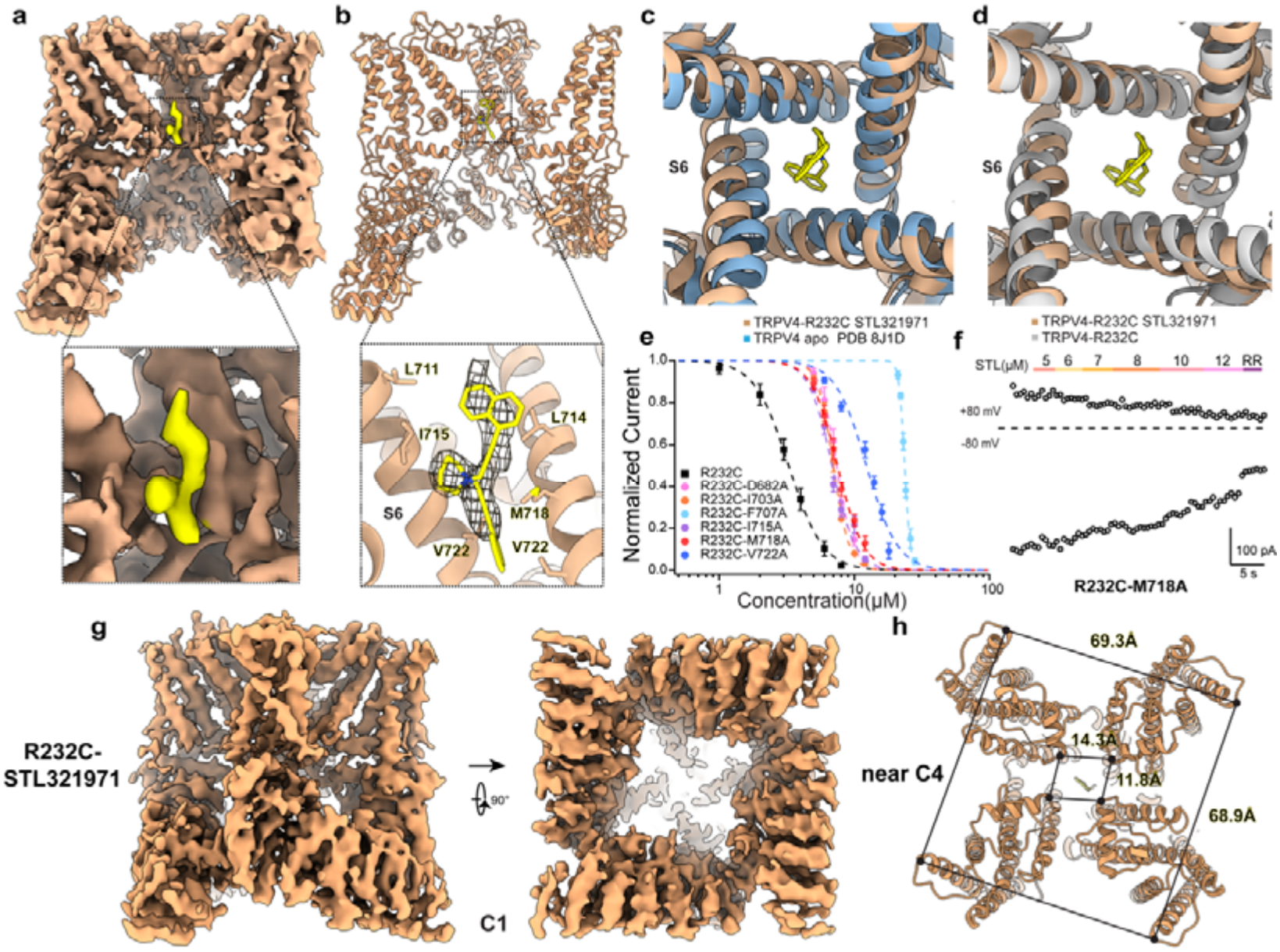
STL321971 binds the S6 gate of C2-symmetric R232C and partially restores transmembrane domain symmetry. **a**, Cryo-EM density map of R232C–STL321971 in side view with STL321971 density (yellow) visible in the pore; inset shows the isolated compound density at higher magnification. **b,** Atomic model of the pore region showing STL321971 (yellow sticks) at the S6 gate, surrounded by pore-lining residues L711, L714, I715, M718, and V722; the modeled pose represents one of several symmetry-equivalent orientations; mesh represents the cryo-EM density. **c,** Superposition of R232C–STL321971 (tan) with TRPV4 apo (PDB 8J1D, blue) at the S6 helix level, showing outward displacement upon compound binding. **d,** Superposition of R232C–STL321971 (tan) with apo R232C (grey) at the S6 helix level, illustrating local conformational changes induced by STL321971. **e,** Concentration–response curves for STL321971 inhibition of R232C and the indicated double mutants in the R232C background. Rightward shifts confirm the binding pocket residues. Data are mean ± s.e.m; n = 4 (R232C, R232C–D682A), 5 (R232C–F707A, R232C–M718A, R232C–V722A), and 6 (R232C–I715A, R232C–I703A) independent recordings per construct. **f,** Representative whole-cell current trace of R232C-M718A inhibited by increasing concentrations of STL321971 (5–12 μM), demonstrating a pronounced rightward shift in potency relative to R232C and confirming M718 as the primary binding contact. **g,** Cryo-EM density map of R232C–STL321971 reconstructed without imposed symmetry (C1), shown in side view (left) and bottom view (right; viewed from the intracellular side). The ankyrin repeat domains adopt a near-C4-symmetric arrangement in the absence of any symmetry constraint, indicating that the restored fourfold symmetry is an intrinsic feature of the STL321971-bound channel rather than an artifact of symmetry imposition. **h,** Atomic model viewed from the extracellular side at the selectivity filter level, showing residual C2 asymmetry with principal pore diameters of 14.3 Å and 11.8 Å; overall transmembrane domain dimensions of 69.3 Å × 68.9 Å indicate near-C4 symmetry outside the selectivity filter.

Whole-cell concentration–response analysis confirmed that STL321971 inhibits R232C with an IC_50_ indistinguishable from wild-type, and that M718A in the R232C background produced a pronounced rightward shift, consistent with disruption of the primary binding contact (**Fig. 5e,f**). Site-directed mutagenesis further validated the binding site: D682A, I703A, F707A, I715A, and V722A each shifted the concentration–response curve rightward in the R232C background in a pattern consistent with that observed in the wild-type channel (**Fig. 5e**). These structural and functional data provide direct evidence that pore blockade at the S6 gate is mechanistically robust across both C4 and C2 symmetry states, and reveal bidirectional coupling between pore occupancy and quaternary structure in which S6 gate blockade partially contracts the C2-distorted tetramer back toward C4.

### STL321971 ameliorates TRPV4 R269H-associated pathogenic phenotypes in a neonatal mouse model

To evaluate whether STL321971 counteracts mutation-driven TRPV4 pathogenic phenotypes *in vivo*, we established a viral-based neonatal mouse model. At postnatal day 3 (P3), C57BL/6J mouse pups received hindlimb muscle injections of AAV2/R-hSyn-hTRPV4(WT) or the gain-of-function mutant AAV2/R-hSyn-hTRPV4-R269H(Mut), a disease-causing mutation identified in CMT neuropathies, to retrogradely infect spinal motor neurons and DRG sensory neurons; uninjected littermates served as controls (Ctrl). From postnatal day 4 (P4), Mut pups were randomly assigned to receive subcutaneous STL321971 at 1, 3, or 10 mg/kg twice daily (Mut-L, Mut-M, and Mut-H, respectively) or vehicle (Mut) (**Fig. 6a**). WT pups were indistinguishable from Ctrl throughout development, whereas Mut pups exhibited severe growth retardation and rapid postnatal mortality from motor-sensory deficits, with most deaths occurring within the first two postnatal weeks (Mut versus Ctrl, P < 0.01, log-rank test) (**Fig. 6b,c**). STL321971 alleviated both phenotypes in a dose-dependent manner: medium- and high-dose treatment significantly prolonged survival, and high-dose treatment (10 mg/kg) significantly restored body-weight gain relative to vehicle-treated Mut pups at P8 (**Fig. 6c,d**). These data provide *in vivo* proof of concept that pharmacological pore blockade counteracts the consequences of constitutive TRPV4 gain of function in a neonatal disease model.

**Fig. 6.**
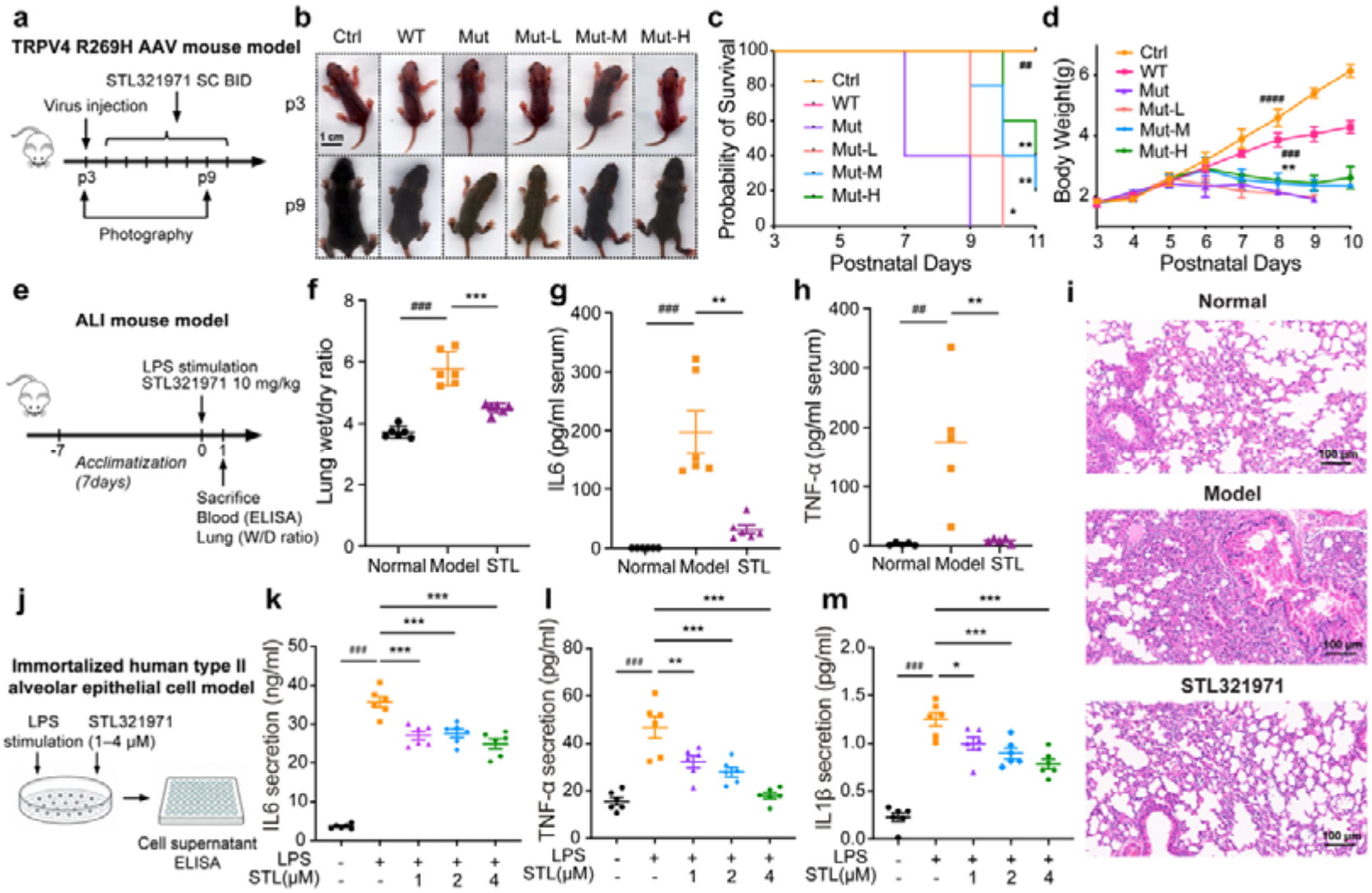
STL321971 ameliorates TRPV4 R269H-associated pathogenic phenotypes and attenuates LPS-induced inflammatory signaling in alveolar epithelial cells and acute lung injury in mice. **a**, Experimental design of the AAV-based mouse model. Neonatal mice received an intramuscular (thigh muscle) injection of adeno-associated virus (AAV) encoding wild-type TRPV4 (WT) or mutant TRPV4 R269H (Mut) at postnatal day 3 (P3), enabling retrograde infection of spinal motor neurons and DRG sensory neurons; uninjected mice served as controls (Ctrl). Mut mice were treated with STL321971 at 1, 3, or 10 mg/kg (Mut-L, Mut-M, and Mut-H, respectively) subcutaneously twice daily (SC, BID), and photographs were taken at P3 and P9. **b**, Representative photographs of Ctrl, WT, Mut, and STL321971-treated Mut mice at P3 and P9 (scale bar: 1 cm). **c,** Kaplan–Meier survival curves of the indicated groups from P3 to P11 (n = 5 mice per group). Mut mice exhibited rapid postnatal mortality, which was dose-dependently alleviated by STL321971 treatment. Survival distributions were compared by the log-rank (Mantel–Cox) test: Mut versus Ctrl (^##^, *P* < 0.01), Mut-L versus Mut (*, *P* < 0.05), Mut-M and Mut-H versus Mut (**, *P* < 0.01). **d,** Body weight growth curves of the indicated groups from P3 to P10 (n = 2–5 surviving mice per group). Statistical comparisons were performed at postnatal day 8 (P8) by one-way ANOVA with post-hoc test versus Ctrl: *^####^P* < 0.0001 (Mut); versus Mut: *^###^P* < 0.001 (WT); *\*\*P* < 0.01 (Mut-H). Data are mean ± s.e.m. **e,** Experimental design of the LPS-induced acute lung injury (ALI) mouse model. Mice were acclimatized for 7 days, challenged with LPS, treated with STL321971 (10 mg/kg), and sacrificed at 24 h for blood collection and lung harvest. **f,** Lung wet-to-dry weight ratio as a measure of pulmonary edema in Normal, LPS-challenged (Model), and STL321971-treated mice. **g,h,** Serum IL-6 (g) and TNF-α (h) levels measured by ELISA. f–h, n = 6 mice per group; one-way ANOVA with post-hoc test; ^###^*P* < 0.001; ^##^*P* < 0.01 versus Normal; \*\*\**P* < 0.001; \*\**P* < 0.01 versus Model. Data are mean ± s.e.m. **i,** Representative hematoxylin and eosin-stained lung sections from Normal, Model, and STL321971-treated mice. Scale bar, 100 μm. **j,** Experimental design of the in vitro cell model. Immortalized human type II alveolar epithelial cells were stimulated with LPS and treated with STL321971 (1–4 μM); cytokine levels in the cell supernatant were measured by ELISA. **k–m,** IL-6 (k), TNF-α (l), and IL-1β (m) secretion from LPS-stimulated immortalized human type II alveolar epithelial cells treated with STL321971 (1–4 μM). n = 6 independent experiments; one-way ANOVA with post-hoc test; ^###^*P* < 0.001 versus LPS-free control; \*\*\**P* < 0.001; \*\**P* < 0.01; \**P* < 0.05 versus LPS alone. Data are mean ± s.e.m.

### STL321971 attenuates LPS-induced inflammatory signaling in alveolar epithelial cells and acute lung injury in mice

To test whether STL321971 is also effective in an acquired, inflammation-driven setting, we turned to a mouse model of lipopolysaccharide (LPS)-induced acute lung injury, a condition in which TRPV4-mediated endothelial barrier disruption plays a well-established pathogenic role (**Fig. 6e**). LPS challenge significantly increased the lung wet-to-dry weight ratio, indicative of pulmonary edema, and elevated serum levels of TNF-α and IL-6 relative to untreated controls (**Fig. 6f-h**). Administration of STL321971 reduced all three parameters toward baseline levels. Histological examination by hematoxylin and eosin staining revealed that LPS-treated lungs exhibited marked alveolar wall thickening, inflammatory cell infiltration, and interstitial edema, all of which were attenuated in the STL321971-treated group (**Fig. 6i**).

To confirm that immortalized human alveolar type II epithelial cells endogenously express functional TRPV4, we performed Fluo-4 calcium imaging and found that application of the selective TRPV4 agonist GSK1016790A (9 μM) evoked a robust intracellular Ca² elevation, which was further augmented by the calcium ionophore ionomycin (5 μM), confirming functional TRPV4 expression in this cell model (*Extended Data Fig. 11e*). In a complementary in vitro approach, we treated LPS-stimulated immortalized human alveolar type II epithelial cells with STL321971 at escalating concentrations. Secretion of IL-6, TNF-α, and IL-1β into the culture supernatant was suppressed in a concentration-dependent manner (**Fig. 6k-m**), confirming that STL321971 directly attenuates TRPV4-dependent inflammatory signaling at the cellular level. Mechanistically, LPS activates TRPV4 both indirectly via TLR4–PI3K/AKT-mediated sensitization and through direct, TLR4-independent channel activation via its lipid A moiety^19^, driving Ca² influx that promotes IκBα degradation, p65 nuclear translocation, and downstream upregulation of TNF-α, IL-6, and IL-1β; STL321971 interrupts this cascade by occluding the TRPV4 pore and blocking Ca² entry.

These results demonstrate that STL321971 mitigates TRPV4-dependent inflammatory lung injury in vivo and suppresses LPS-driven cytokine production in immortalized human alveolar type II (ATII) epithelial cells, providing proof-of-concept evidence that the pore-blocking strategy translates to therapeutic efficacy in disease-relevant settings. We note that STL321971 is best characterized as a chemical probe at this stage; further optimization of its pharmacokinetic properties will be required to assess its therapeutic potential.

## DISCUSSION

Our structural and functional data support a two-axis model of TRPV4 gating in which pore dilation and C4-to-C2 tetrameric symmetry breaking are separable conformational transitions. R400Q confers gain of function while retaining a closed, C4-symmetric pore in the resting state, suggesting that this linker mutation lowers the energetic barrier to gating transitions without stabilizing an alternative resting conformation; R269H undergoes constitutive C2 symmetry breaking without detectable pore dilation, whereas R232C combines C2 symmetry breaking with pore dilation, together revealing that these two structural transitions are separable and can be engaged independently or in combination. The low-resolution reconstruction of L709M, an S6 helix mutation at the inner gate, also exhibited C2-like features visible in 2D class averages, extending this symmetry-breaking mechanism to the pore-lining domain itself. That a single point mutation within the S6 gate—the very element that pore blockers target—is sufficient to drive a global C4-to-C2 quaternary rearrangement underscores the bidirectional coupling between local gate geometry and overall tetramer symmetry. it also suggests that the C4-to-C2 transition is a broadly accessible conformational response to gain-of-function perturbations across structurally distinct regions of the channel. The endogenous agonist LPA 18:1 induces a comparable C2 transition in the wild-type channel, indicating that pathogenic mutations constitutively engage a conformational change that is normally transient during physiological activation. This framework carries a direct therapeutic implication: because the C2 state distorts peripheral allosteric sites, inhibitors targeting these sites are inherently vulnerable to the very structural changes that define the disease. Pore blockade, by contrast, operates at the one structural element that must be traversed regardless of symmetry state, making it a mutation-agnostic strategy.

Ligand-induced C4-to-C2 transitions have been documented across the TRP family, including TRPV2 upon resiniferatoxin activation^19^, TRPV3 within its conformational ensemble^20^, and—most relevantly—in TRPV4 itself, where antagonists binding the peripheral voltage-sensor-like domain remodel the tetramer toward C2^13^. In every such case the transition is driven by a bound ligand. Our findings depart from this paradigm in two ways: disease mutations distant from the pore—in the ankyrin repeat domain—engage the C2 state constitutively, in the complete absence of any ligand, and a pore-occluding blocker, rather than a peripheral-site modulator, drives the tetramer in the opposite direction, back toward C4. The recurrence of C2 states across the superfamily further raises the possibility that pore-blocking strategies may be applicable to channelopathies affecting other family members.

STL321971 validates this concept. It inhibits all fourteen tested gain-of-function mutants with a uniform IC_50_ of approximately 3 μM, protects cells from mutation-driven cytotoxicity, ameliorates growth retardation and postnatal mortality in a TRPV4 R269H AAV mouse model, and attenuates LPS-induced acute lung injury in mice. Its selectivity over other TRP channels—a long-standing limitation of pore blockers such as ruthenium red^17^—likely reflects specific contacts with non-conserved residues at the TRPV4 S6 gate. An unexpected structural finding is that STL321971 binding restores near-C4 symmetry in the C2-symmetric R232C mutant, as every step of data processing was performed in C1, ruling out imposed symmetry as an artifact. This observation reveals bidirectional coupling between pore state and quaternary structure: the S6 gate is not merely a passive effector of upstream conformational changes but can itself feed back to influence the symmetry equilibrium of the tetramer. Whether this coupling operates during normal gating remains an open question for future investigation.

Several limitations should be noted. We did not resolve LPA 18:1 density in the agonist-incubated structure, leaving its precise binding site undetermined. Only four of the fifteen mutants were structurally characterized; whether the remaining mutations also induce C2 symmetry or achieve gain of function exclusively through pore dilation is unknown. The in vivo data were obtained in a wild-type LPS model rather than a genetic channelopathy model, and STL321971 is best regarded as a chemical probe rather than a drug candidate: intravenous pharmacokinetic profiling in CD-1 mice revealed high clearance (CL = 9.90 L/h/kg), moderate volume of distribution (Vss = 8.99 L/kg), and a short half-life (t½ = 1.44 h), with oral bioavailability not calculable due to plasma concentrations falling below the limit of quantification following oral dosing (*Extended Data Fig. 11a-d*). Notably, the compound demonstrated favorable metabolic stability in plasma (t½ > 373 min) and meaningful brain penetration (Kp, brain = 3.42 at 6 h), suggesting that structural optimization to address clearance and oral bioavailability may be tractable. Nevertheless, the structural and pharmacological framework established here identified the S6 gate as a mutation-agnostic inhibitory site, providing a foundation for developing clinical candidates for TRPV4 channelopathies.

## Acknowledgments

Single-particle cryo-EM data were collected at the Center of Cryo-Electron Microscopy at Zhejiang University. We thank Dr. Xing Zhang and Dr. Shenghai Chang for their support in facility access and data acquisition. This work was supported by the National Natural Science Foundation of China (32571328 and 32421001 to F.Y.; 82325016 to G. B.), Zhejiang Provincial Natural Science Foundation (LRG25C050001 to F.Y.). Key Research and Development Program of Zhejiang Province (2024C03186 to Y.X.) and Major Project of National-Zhejiang Provincial Administration of Traditional Chinese Medicine (GZY-ZJ-KJ-24030 to Y.X.). This work was also supported by the Core Facilities in Zhejiang University School of Medicine. We acknowledge the use of ChatGPT (OpenAI) for language polishing and editorial refinement of the manuscript. All scientific content, data interpretation, and conclusions were verified by the authors.

## Author Contributions

F.Y. and J.W. conceived and supervised the project and wrote the manuscript. J.W. performed protein purification, cryo-EM data collection and structure determination, patch-clamp electrophysiology, cell viability assays, the cellular inflammation model, and calcium imaging experiments. J.W. and X.L. performed AI-augmented virtual screening, data analysis, and figure preparation. X.Z. performed the TRPV4 R269H AAV mouse model. Y.Z. performed the mouse acute lung injury model. Y.X. and G.B. supervised animal experiments. All authors discussed the results and commented on the manuscript.

## Methods

### Structure-based Virtual Screening

Structure-based virtual screening was performed as previously described^20,21^. In brief, over 20 million compounds of the Enamine REAL compound library were docked into the pore domain of the TRPV4 channel. Rigid docking was carried out in the first-round screening. The top 1 million compounds with lowest binding energy were selected for the second-round screening with flexible docking. The top 50 hits with the best binding energies were selected as candidate compounds, among which 30 compounds were purchased for further electrophysiological experiments.

### Chemicals

STL321971 and other candidate compounds were purchased from Enamine company. PF-05214030, BAPTA-AM and GSK1016790A were purchased from MCE; LPS, LPA 18:1, AITC and 2-APB were purchased from Sigma-Aldrich; Menthol was purchased from TCI Shanghai Development Co., Ltd.; Ruthenium red (RR) was purchased from Shanghai Yuanye Bio-Technology. RR was dissolved in aqueous solution, and other compounds were dissolved in DMSO unless stated otherwise.

### Animals

C57BL/6J mice (28-30g) were used for this project. Mice were group-housed at 22–24 °C and relative humidity of 30–70% under the 12 h light-dark cycle with access to standard food and water ad libitum. For the AAV mouse model, neonatal C57BL/6J pups (postnatal day 4) were used. All animal studies and experimental procedures were approved by the Animal Ethics Committee of the Second Affiliated Hospital of Zhejiang University School of Medicine (Approval No. AIRB-2023-0347).

### Cell culture for electrophysiology

HEK293T cells were cultured using DMEM medium supplemented with 10% FBS in a cell incubator with 5% CO_2_ at 37. All mutations were confirmed by DNA sequencing. Primer sequences used for mutagenesis are listed in Table S1. Wild-type and mutant TRPV4 plasmids were C-terminally tagged with yellow fluorescent protein (YFP) to facilitate the identification of transfected cells for electrophysiological recordings. Transient transfection was performed using Lipofectamine 3000 (Invitrogen) according to manufacturer’s instructions. Patch-clamp recordings were conducted 12-24 h post-transfection.

### Electrophysiology

Patch-clamp recordings were performed using a HEKA EPC10 amplifier controlled by PatchMaster software (HEKA). Patch pipettes were prepared from borosilicate glass and fire-polished to a resistance of 4–6 MΩ using a micropipette puller P-97 (Sutter Instrument). Both bath and pipette solutions contained (in mM): 130 NaCl, 0.2 EDTA, 3 HEPES, and were adjusted to pH 7.2–7.4 with NaOH. Whole-cell recordings were performed at a holding potential of −80 mV and the currents were sampled at 10 kHz and low-pass filtered at 2.9 kHz.

All recordings were conducted at room temperature (∼23) with the maximum variation of 1. A gravity-driven perfusion system (RSC-200, Bio-Logic) was used to perfuse different solutions during patch-clamp recording. Each solution was delivered through a separate tube to prevent cross-contamination. Pipette tip with the attached cells was placed right in front of the perfusion tube during recording to ensure rapid and complete solution exchange.

### Data analysis

Data from whole-cell recordings were analyzed using Igor Pro v.5.05 (WaveMetrics). To determine maximal activation, 3 mM 2-APB was applied to both wild-type and mutant channels. Concentration–response curves were fitted with Hill equation for IC_50_ calculation. GraphPad Prism 8 software (GraphPad Inc., La Jolla, CA) was used to analyze statistical significance. All data are shown as mean ± s.e.m. For comparisons between two groups, t test (two-tailed, unpaired) was employed; for comparisons among three or more groups, one-way ANOVA was used. Statistical significance is indicated as follows: N.S., no significance; *, p < 0.05; **, p < 0.01; ***, p < 0.001; and ****, p < 0.0001.

### Calcium imaging assay

Calcium imaging assay was performed as previously described^22^. In brief, immortalized human alveolar type II (ATII) epithelial cells were incubated with 2 μM Fluo-4 AM (Thermo Fisher) in 2 mM calcium Ringer’s solution (140 mM NaCl, 5 mM KCl, 2 mM MgCl_2_, 2 mM CaCl_2_, 10 mM glucose, and 10 mM HEPES, pH 7.4). Fluorescence images of immortalized human alveolar type II (ATII) epithelial cells were acquired with Nikon Eclipse Ti2 microscope with optiMOS charge-coupled device camera controlled by the Ocular Software (Molecular Devices). Fluo-4 AM was excited at 500/20-nm excitation, and fluorescence emission was detected at 535/30-nm. Fluorescence images were analyzed with Fiji software.

### Cell viability assay

HEK293T cells were seeded in 96-well plates at a density of 1 × 10□ cells per well and allowed to adhere overnight. Cells were transiently transfected with plasmids encoding disease-associated TRPV4 mutants using Lipofectamine 3000 according to the manufacturer’s instructions. Following transfection, cells were randomly assigned to treatment groups and incubated with BAPTA-AM, PF-05214030, ruthenium red, or STL321971 at the indicated concentrations for 48–60 h at 37 °C in a humidified atmosphere containing 5% CO_2_. Cell viability was assessed using the CCK-8 assay kit according to the manufacturer’s instructions. Briefly, CCK-8 reagent was added to each well and incubated for 2 h at 37 °C, after which absorbance was measured at 450 nm using a microplate reader. Viability was normalized to that of untransfected control cells. All conditions were performed in at least five independent experiments.

### Protein expression and purification

mTRPV4_R269H_, mTRPV4_R232C_, mTRPV4_R400Q_, mTRPV4_L709M_, mTRPV4_LPA 18:1_, mTRPV4_PF-05214030_, mTRPV4_STL321971_ and mTRPV4_R232C-STL321971_ were cloned, expressed, and purified following similar procedures. The mouse TRPV4 gene fragment encoding residues 137-801 containing an N-terminal Flag and Strep tag II was cloned into a pEG-BM vector. This truncated TRPV4 exhibited similar ligand activation by GSK1016790A as the wild-type (full length) channel, so we used this truncated TRPV4 for protein expression^23^. All TRPV4s were heterologously expressed in Human Embryonic Kidney (HEK) 293F GnTI^-^ suspension cells (Life Technologies) using the BacMam system (Thermo Fisher Scientific). The P2 baculovirus generated in Sf9 cells (Life Technologies) following standard protocol was used to transfect HEK 293F GnTI^-^ cells at a ratio of 1:10 (virus: HEK293F, v/v) when the cell density was around 4×10^6^ cells/mL. 10 mM sodium butyrate was added 12 h post-transduction, and cells were maintained at 30 °C to enhance protein expression. Cells were harvested by centrifugation at 4,000 rpm, and then flash-frozen in liquid nitrogen and stored at −80 °C. The cell pellet was resuspended in lysis buffer A (20 mM Tris pH 8.0, 150 mM NaCl) supplemented with a protease inhibitor cocktail (2 μg/mL DNase I, 0.5 μg/mL pepstatin, 2 μg/mL leupeptin, 1 μg/mL aprotinin, and 100 μM phenylmethylsulfonyl fluoride) and homogenized by sonication on ice. mTRPV4 protein was extracted with 1% lauryl maltose neopentyl glycol (LMNG, Anatrace) by gentle agitation for 3 hours at 4 °C. After extraction, the supernatant was collected following a 1-hour ultra-centrifugation at 20,000 rpm and then incubated gently with 0.5 mL Strep-Tactin Sepharose resin (IBA) at 4 °C. After 1 hour, the resin was collected on a gravity column (Bio-Rad) and washed in buffer B (buffer A + 0.02% GDN) for 20 column volumes. The detergent was then changed to 0.02% glyco-diosgenin (GDN, Anatrace), and the protein sample was eluted with 10 mM desthiobiotin (Sigma) in buffer C (buffer B + 10 mM desthiobiotin). The protein sample was further purified by size-exclusion chromatography on a Superose 6 10/300 GL column (GE Healthcare) pre-equilibrated with buffer B (20 mM Tris pH 8.0, 150 mM NaCl, 0.02% GDN). The peak fraction of TRPV4 was collected and concentrated in a 100-kDa concentrator (Amicon Ultra, Millipore Sigma) to appropriate concentrations (4 mg/mL) for cryo-EM analysis.

### Reconstitution of mTRPV4 into nanodisc

Membrane scaffold protein (MSP1E3D1) was expressed and purified from Escherichia coli. 1-palmitoyl-2-oleoyl-sn-glycero-3-phosphocholine (POPC) solubilized in chloroform (Avanti) was dried and dissolved in 3% DDM buffer thoroughly at a concentration of 15 mM. After elution, TRPV4 was concentrated down to approximately 1 mL and mixed with lipid and MSP1E3D1 at a molar ratio of 1:10:2 (TRPV4: POPC: MSP1E3D1). The mixture was equilibrated at 4 °C for one hour and then added Bio-beads SM2 (Bio-Rad) two times within 16 h to gradually remove detergents. The reconstituted protein was separated from empty nanodisc by size-exclusion chromatography on a Superose 6 10/300 GL column pre equilibrated with buffer D (20 mM Tris pH 8.0, 150 mM NaCl). The peak fractions were collected and concentrated to 4 mg/mL for cryo-EM analysis.

### Cryo-electron microscopy sample preparation and data acquisition

The cryo-EM data of all TRPV4 structures in either detergent (mTRPV4_R232C_, mTRPV4_STL321971_, mTRPV4_R232C-STL321971_, mTRPV4_R400Q_, mTRPV4_PF-05214030_) or nanodisc (mTRPV4_R269H_ and mTRPV4_LPA 18:1_) was collected at Center of Cryo-Electron Microscopy at Zhejiang University. For the sample of mTRPV4_STL321971_ and mTRPV4_R232C-STL321971_, STL321971 was added to the sample of mTRPV4 protein to a final concentration of 500 μM. For the sample of mTRPV4_PF-05214030_, PF-05214030 was added to the sample of TRPV4 protein to a final concentration of 500 μM. For the sample of mTRPV4_LPA 18:1_, LPA 18:1 was added to the sample of mTRPV4 protein to a final concentration of 100 μM. The cryo-EM grids were prepared by applying 3 μL of TRPV4 protein sample to a glow-discharged holey carbon grid (Quantifoil Cu R1.2/1.3, 300 mesh) and blotted for 4.5 seconds under 100% humidity at 4 °C before being plunged into liquid ethane using a Mark IV Vitrobot (FEI).

Micrographs of mTRPV4_R232C_, mTRPV4_STL321971_, mTRPV4_R232C-STL321971_, mTRPV4_R400Q_, mTRPV4_PF-05214030_, mTRPV4_R269H_ and mTRPV4_LPA 18:1_ were acquired on a Titan Krios microscope (FEI) operated at 300 kV equipped with the Selectris energy filter and Falcon4 detector. EPU software was used for automated data collection following standard procedures. A calibrated magnification of ×140,000 was used for imaging, yielding a pixel size of 0.93 Å on images. The defocus range was set from −0.8 to −1.6 μm. Each micrograph was dose-fractionated to 40 frames under a dose rate of 7.49 e^-^/pixel/s, with a total exposure time of 6 s, resulting in a total dose of about 52 e^-^/Å^2^.

### Cryo-EM data processing

The movie stacks of mTRPV4_R232C_, mTRPV4_STL321971_, mTRPV4_R232C-STL321971_, mTRPV4_R400Q_, mTRPV4_PF-05214030_, mTRPV4_R269H_ and mTRPV4_LPA 18:1_ were all subjected to patch motion correction and patch CTF estimation using cryoSPARC (v4)^24^.

For mTRPV4_R232C_, 1,135,987 particles were automatically picked from 3,656 images and After 2D and 3D classification, 123,086 particles were subjected to local refinement in cryoSPARC, yielding a final reconstruction at 4.08 Å resolution with an applied sharpening B-factor of 147.0 Å².

For mTRPV4_STL321971_, 767,025 particles were initially extracted from 1806 images. After 2D classification, ab initio reconstruction, and heterogeneous 3D refinement, 110,556 good-quality particles were selected for local refinement with C1 symmetry and generated reconstruction map at 3.78 Å resolution with a B-factor of 185.0 Å².

For mTRPV4_R232C-STL321971_, 1,982,380 particles automatically picked from 2,672 images. The R232C–STL321971 dataset was processed entirely in C1 symmetry. After 2D and 3D classification, 72,326 particles were subjected to local refinement in cryoSPARC, yielding a final reconstruction at 4.22 Å resolution with an applied sharpening B-factor of 147.0 Å².

For mTRPV4_R400Q_, 1,098,133 particles were automatically picked from 2,535 images. After 2D classification, ab initio reconstruction, and heterogeneous 3D refinement, 80,790 good-quality particles were selected for non-uniform 3D refinement with C4 symmetry and generated reconstruction map at 3.54 Å resolution with a B-factor of 121.1 Å².

For mTRPV4_PF-05214030_, 1,553,919 particles were automatically picked from 4,326 images. After 2D classification, ab initio reconstruction, heterogeneous 3D refinement and non-uniform refinement, 175,517 good-quality particles were selected for local refinement with C1 symmetry and generated reconstruction map at 3.79 Å resolution with a B-factor of 133.5 Å².

For mTRPV4_R269H_, 1,282,056 particles were automatically picked from 2,541 images. After 2D classification, ab initio reconstruction, heterogeneous 3D refinement and non-uniform refinement, 110,588 good-quality particles were selected for local refinement with C2 symmetry and generated reconstruction map at 3.75 Å resolution with a B-factor of 125.5 Å².

For mTRPV4_LPA 18:1_, 1,362,020 particles were automatically picked from 2,983 images. After 2D classification, ab initio reconstruction, heterogeneous 3D refinement and non-uniform refinement, 97,256 good-quality particles were selected for local refinement with C2 symmetry and generated reconstruction map at 3.42 Å resolution with a B-factor of 91.6 Å².

For mTRPV4_L709M_, 953,418 initial particles were extracted and subjected to iterative 2D and 3D classification, followed by non-uniform refinement and local refinement, yielding a final reconstruction of 51,966 particles at an overall resolution of 6.01 Å. This resolution was insufficient for atomic model building; 2D classification top-view class averages were therefore used to assess the overall symmetry of the channel, revealing the elongated rhomboid profile characteristic of C2 symmetry (**Fig. 1j-l**).

For each dataset, symmetry was first assessed without any symmetry assumption: ab initio reconstruction and heterogeneous refinement were performed in C1, and the resulting classes already exhibited the rhomboid, C2-like geometry (*Extended Data Figs. 2,3,5*). Non-uniform refinement in C1 preserved this geometry in the final C1 maps (**Fig. 1d,g,j and Fig. 2a**). For datasets whose C1 reconstructions showed clear C2 character (R232C, R269H and LPA 18:1), final local refinement was performed with the experimentally determined C2 symmetry imposed to improve map quality through symmetry averaging, and these higher-resolution maps were used for model building. Statistics for both the C1 and C2 maps are reported in Table S2. This two-step procedure follows standard practice for symmetric assemblies: symmetry is established in C1 and only then exploited in refinement, rather than being assumed.

Detailed data collection, processing, and map quality statistics for the seven high-resolution structures are provided in Extended Data Figs. 2–6, 8, and 10, and summarized in Table S2.

### Model building and refinement

The model of TRPV4_STL321971_ structures were built using the model of TRPV4_apo_ (PDB: 8J1D) as template, and was performed in Coot based on the 3.78 Å resolution density map of TRPV4_STL321971_. The amino acid assignment was achieved based on the clearly defined density for bulky residues (Phe, Trp, Tyr, and Arg). Models were refined against summed maps using real-space refinement in PHENIX, with secondary structure restraints and non-crystallography symmetry applied. Ligands were modeled into the pore density in one of several symmetry-equivalent orientations; given the pseudosymmetric nature of the binding site and the resolution of the maps, the density is consistent with rotational averaging of bound ligand orientations, and no attempt was made to assign a unique rotational pose. For the R232C–STL321971 complex, C1 was used throughout: the map was reconstructed in C1 and the model was refined without applying non-crystallography symmetry, so that the near-C4 arrangement of the ankyrin repeat domain (**Fig. 5g**) was not biased by any imposed symmetry. The model of all other TRPV4 structure was built using the model of mTRPV4_apo_ as a template. The geometry statistics for models were generated using MolProbity^25^. Pore radii were calculated by the HOLE program^26^. All figures were prepared in Chimera^27^ or Coot^28^.

### Molecular dynamics simulations

Molecular dynamics (MD) simulations were performed as previously described^29^ using NAMD (version 3.0)^30^ with the CHARMM36m force field. The mTRPV4-PF-05214030 structural model was embedded into a POPC lipid bilayer using the Membrane Builder module of the CHARMM-GUI webserver. The system was solvated in a water box with a buffer distance of 15 Å and neutralized with counterions (Na^+^ or Cl^-^), with an ionic concentration of 150 mM NaCl.

Following energy minimization, six equilibration steps were carried out with gradually reduced harmonic restraints applied to the protein, lipids, water, and ions. Producton simulations were performed in the NPT ensemble at 30°C and 1 bar using the Langevin thermostat and the Nosé-Hoover Langevin piston method. Long-range electrostatics were treated using the particle mesh Ewald (PME) method.

Four independent trajectories of 100 ns each were generated from the same initial structure with different random initial velocities to assess reproducibility and conformational sampling. Trajectories were saved every 100 ps for analysis. Root mean square deviation (RMSD) of Ca atoms was calculated relative to the starting structure after least-squares fitting. Hydrogen bonds were defined using a distance cutoff of 3 Å and an angle cutoff of 30°. All analyses and visualizations were performed using VMD^31^.

### TRPV4 R269H AAV mouse model

Neonatal C57BL/6J mouse pups were injected with AAV2/R-hSyn-hTRPV4(WT) or the gain-of-function mutant AAV2/R-hSyn-hTRPV4-R269H(Mut) at multiple sites in the hindlimb muscles at P3 to retrogradely infect DRG neurons and motor neurons. All adeno-associated viruses (AAVs) employed in this study were prepared by BrainCase (Wuhan, China; titer: 1×10^13^ genome copies/mL). To achieve retrogradely delivering AAVs to spinal cord motor neurons or DRG neurons, injections of AAV2/R under the hSyn promoter were performed at P3 after anesthetizing pups on ice. Multiple injections of virus (1 μL of virus in total for each limb) into a variety of hindlimb muscles were performed using a Hamilton syringe. Uninjected littermates served as controls (Ctrl). Mut mice were randomly assigned to receive STL321971 at 1, 3, or 10 mg/kg (Mut-L, Mut-M, and Mut-H, respectively) or vehicle, administered subcutaneously twice daily [STL321971 was dissolved in DMSO and diluted with a mixture of 10% Solutol and 85% saline, ensuring that the final DMSO concentration did not exceed 5%.]. Mice were photographed at P3 and P9, and survival was monitored through P11 (n = 5 mice per group). Mice were weighted everyday, body weights at P8 were compared by one-way ANOVA with post-hoc test versus the Mut group.

### Acute Lung Injury Mouse Model

Male C57BL/6J mice were acclimatized for 7 days before experimentation. Mice were randomly assigned to treatment groups. STL321971 (10 mg/kg, dissolved in DMSO and diluted with a mixture of 45% PEG400, 5% Tween 80, and 40% saline) was administered by intraperitoneal injection 30 min prior to LPS challenge; control mice received an equivalent volume of vehicle. ALI was induced by intratracheal instillation of LPS (Sigma-Aldrich) at 10 mg/kg body weight in 50 μL sterile PBS under isoflurane anesthesia^32^; sham mice received PBS alone. Mice were sacrificed 24 h post-challenge. The right lung was immediately weighed (wet weight), dried at 65 °C for 48 h (dry weight), and the wet-to-dry (W/D) ratio was calculated as an index of pulmonary edema. Serum was isolated from cardiac blood by centrifugation (2,000 × *g*, 15 min, 4 °C), and TNF-α and IL-6 concentrations were quantified by ELISA (MultiSciences) per the manufacturer’s instructions. The left lung was inflation-fixed with 10% neutral-buffered formalin, paraffin-embedded, sectioned at 5 μm, and stained with hematoxylin and eosin (H&E).

### LPS-induced inflammatory model in immortalized human alveolar type II (ATII) epithelial cells

Immortalized human alveolar type II (ATII) epithelial cells were maintained in Small Airway Epithelial Cell Growth Medium (SAGM) at 37 °C with 5% CO. Cells were seeded at a density of 3 × 10^5^ cells/well and allowed to reach 70–80% confluency before treatment. To establish an in vitro inflammatory model, cells were pre-treated with STL321971 at the indicated concentrations (1, 2, and 4 μM) for 30 min, followed by stimulation with LPS (Sigma-Aldrich) at 1 μg/mL for 24 h. Control cells received the equivalent volume of vehicle (DMSO, final concentration ≤ 0.1%). Following treatment, conditioned medium was collected, centrifuged at 300 × g for 5 min at 4 °C to remove cellular debris, and stored at −80 °C until analysis. Concentrations of IL-6, TNF-α, and IL-1β in the conditioned medium were quantified using commercially available ELISA kits (MultiSciences) according to the manufacturer’s instructions. All experiments were performed in at least three independent biological replicates.

### Ethics approval

All animal studies and experimental procedures were approved by the Animal Ethics Committee of the Second Affiliated Hospital of Zhejiang University School of Medicine (Approval No. AIRB-2023-0347) and performed in accordance with the relevant guidelines and regulations. This study did not involve human participants, primary human tissue samples, or an interventional clinical trial; only established immortalized cell lines (HEK293T and immortalized human alveolar type II epithelial cells) were used. Therefore, a clinical trial registration number is not applicable.

## Data availability

Structure coordinates have been deposited in the Protein Data Bank under accession numbers 27QJ for mTRPV4_R232C_, 27UD for mTRPV4_PF-05214030,_ 27TO for mTRPV4_R232C-STL321971_, 27GK for mTRPV4_LPA 18:1_, 27FK for mTRPV4_R269H_, 27EY for mTRPV4_R400Q_, 27EW for mTRPV4_STL321971_. Cryo-EM density maps have been deposited under accession numbers EMD-81348 for mTRPV4_R232C_, EMD-81425 for mTRPV4_PF-05214030_, EMD-81412 for mTRPV4_R232C-STL321971_, EMD-81147 for mTRPV4_LPA 18:1_, EMD-81121 for mTRPV4_R269H_, EMD-81109 for mTRPV4_R400Q_, EMD-81107 for mTRPV4_STL321971_. The following previously published structural model was referenced in this work: 8J1D.

## Supplementary Materials Figures and Tables

**Extended Data Fig. 1.**
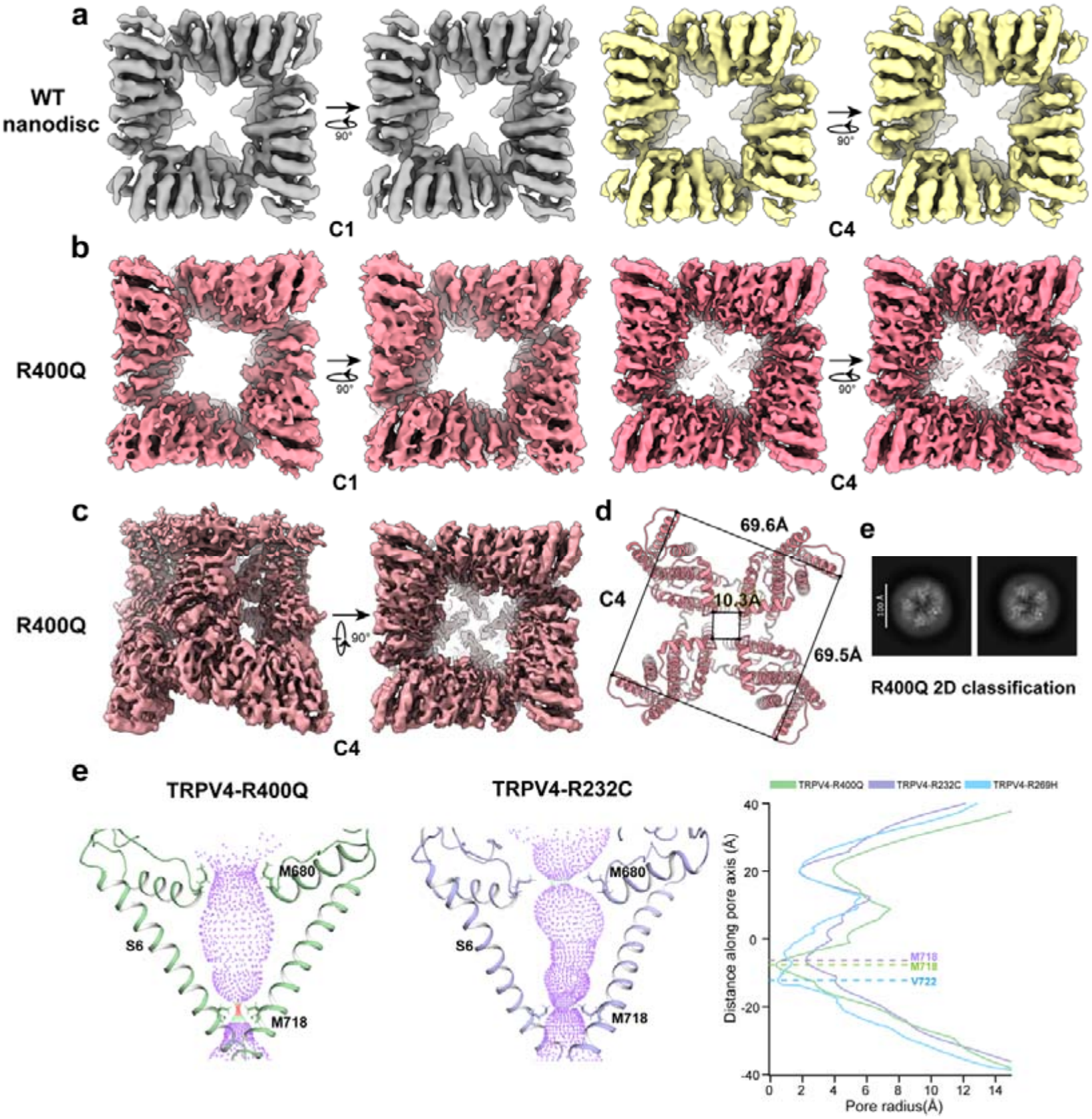
C4 symmetry of nanodisc-reconstituted wild-type TRPV4 and of the R400Q mutant is intrinsic to the particle geometry and independent of symmetry imposition. a, Cryo-EM density maps of wild-type TRPV4 reconstituted in nanodiscs, reconstructed without imposed symmetry (C1, grey) and with C4 symmetry imposed during final refinement (yellow), shown in bottom view. The C1 reconstruction already displays the canonical fourfold-symmetric, square architecture; imposing C4 improved map quality through symmetry averaging without altering the underlying geometry. This nanodisc-reconstituted wild-type structure additionally serves as a membrane-mimetic-matched control for the R269H and LPA 18:1 datasets, which were collected in nanodiscs. b, Equivalent comparison for the R400Q mutant. The C1 reconstruction (left pair) is fourfold symmetric, and the C4-imposed map (right pair) displays the same square architecture at improved resolution, confirming that the C4 symmetry of R400Q is not a consequence of symmetry imposition. c, Final C4-refined cryo-EM density map of R400Q used for model building, shown in side view (left) and bottom view (right). d, Top view of the R400Q atomic model (viewed from the extracellular side), showing C4 symmetry with a principal pore diameter of 10.3 Å at the selectivity filter and overall transmembrane-domain dimensions of 69.6 Å × 69.5 Å. e, Representative 2D class averages of R400Q particles from cryoSPARC, showing bottem-view classes with distinct C4-like symmetry profiles. Scale bar, 100 Å. f, HOLE-calculated solvent-accessible pore profiles (purple spheres) of TRPV4-R400Q (green) and TRPV4-R232C (slate blue), viewed from the membrane plane with two opposing subunits shown (left and middle). The selectivity-filter residue M680 and the S6 inner-gate residue M718 are indicated. In R400Q, a near-zero-radius constriction at M718 (red spheres) indicates a closed inner gate. In R232C, the constriction at M718 is absent and the pore cavity is substantially enlarged, consistent with a constitutively dilated inner gate; the pore adopts a distorted, asymmetric geometry reflecting the C2 symmetry of the channel. Right, pore-radius profiles along the channel axis for TRPV4-R400Q (green), TRPV4-R232C (purple) and TRPV4-R269H (light blue), calculated using HOLE. Dashed lines indicate the axial positions of the inner-gate residues M718 (R400Q and R232C) and V722 (R269H). Compared with R400Q, R232C shows a markedly expanded pore radius at the M718 gate, whereas R269H exhibits a downward displacement of the principal constriction to V722.

**Extended Data Fig. 2.**
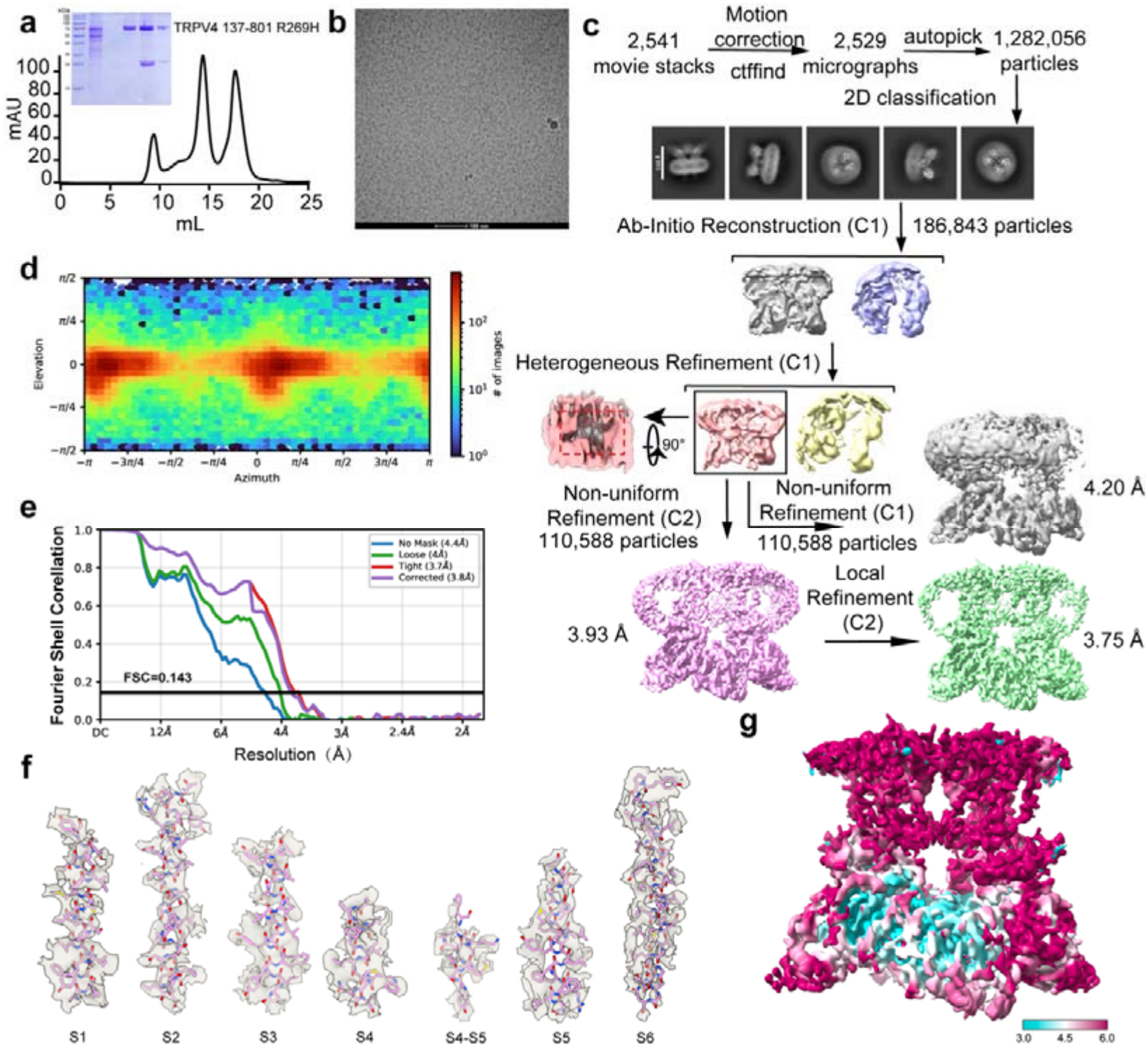
Cryo-EM data collection, processing, and map quality for TRPV4(R269H) **a**, Size-exclusion chromatography profile of purified TRPV4(137–801, R269H) with SDS-PAGE analysis of the peak fraction (inset), confirming protein purity and homogeneity. **b**, Representative cryo-EM micrograph. Scale bar, 100 nm. **c**, Data processing workflow. A total of 2,541 movie stacks were subjected to motion correction and CTF estimation (ctffind), yielding 2,529 micrographs. Autopicking produced 1,282,056 particles, which were subjected to 2D classification; representative 2D class averages are shown. Ab initio reconstruction (C1) yielded 186,843 particles, which were further sorted by heterogeneous refinement (C1). The selected subset (110,588 particles) was first subjected to non-uniform refinement without imposed symmetry (C1), yielding a 4.20 Å map that already displayed a pronounced rhomboid geometry with C2-like features; the same particle set was then refined by non-uniform refinement with C2 symmetry imposed, yielding a map at 3.93 Å, followed by local refinement (C2) to a final resolution of 3.75 Å. **d**, Angular distribution plot of particle orientations used in the final reconstruction, showing adequate coverage across all viewing angles. **e**, Gold-standard Fourier shell correlation (FSC) curves calculated with no mask (blue), loose mask (green), tight mask (red), and phase-randomization correction (purple). Global resolution was estimated at 3.8 Å at the FSC = 0.143 criterion. **f**, Representative cryo-EM density maps of transmembrane helices S1–S6 and the S4–S5 linker, with the atomic model fitted. Density is displayed as a transparent surface, with side chain features visible at the achieved resolution. **g**, Local resolution map of the TRPV4(R269H) cryo-EM density, colored from 3.0 Å (cyan) to 6.0 Å (magenta), indicating well-resolved transmembrane and channel domains with lower resolution at peripheral regions.

**Extended Data Fig. 3.**
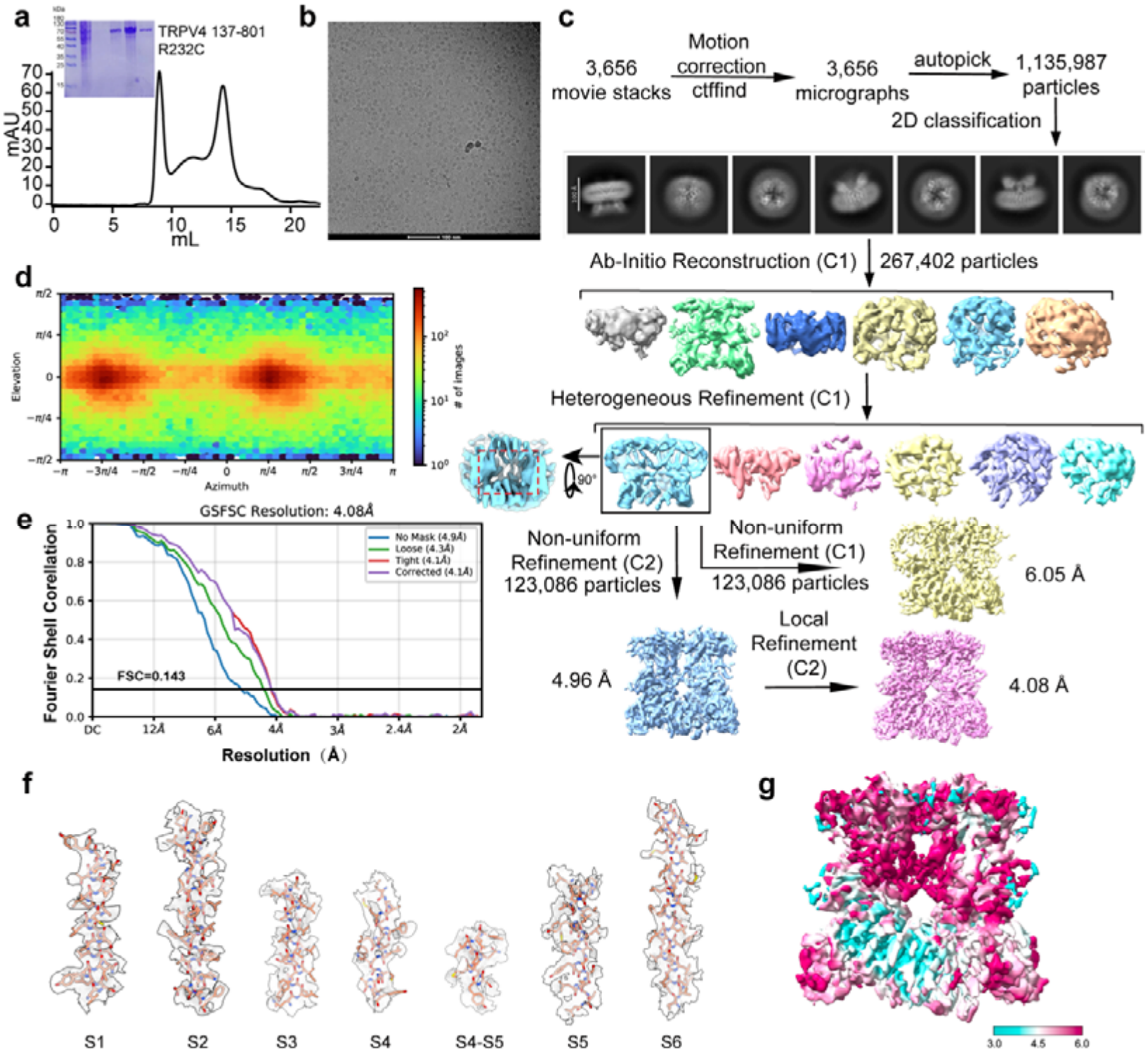
Cryo-EM data collection, processing, and map quality for TRPV4(R232C). **a**, Size-exclusion chromatography profile of purified TRPV4(137–801, R232C) with SDS-PAGE analysis of the peak fraction (inset), confirming protein purity and homogeneity. **b**, Representative cryo-EM micrograph. Scale bar, 100 nm. **c**, Data processing workflow. A total of 3,656 movie stacks were subjected to motion correction and CTF estimation (ctffind), yielding 3,656 micrographs. Autopicking produced 1,135,987 particles, which were subjected to 2D classification. Representative 2D class averages are shown. Ab initio reconstruction (C1 symmetry) yielded 267,402 particles across six classes, which were further sorted by heterogeneous refinement (C1). The selected subset (123,086 particles) was first subjected to non-uniform refinement without imposed symmetry (C1), yielding a 6.05 Å map that already displayed a pronounced rhomboid geometry with C2-like features; the same particle set was then refined by non-uniform refinement with C2 symmetry imposed, yielding a map at 4.96 Å, followed by local refinement (C2) to a final resolution of 4.08 Å. **d**, Angular distribution plot of particle orientations used in the final reconstruction, showing adequate coverage across all viewing angles. **e**, Gold-standard Fourier shell correlation (FSC) curves calculated with no mask (blue), loose mask (green), tight mask (red), and phase-randomization correction (purple). Global resolution was estimated at 4.1 Å at the FSC = 0.143 criterion. **f**, Representative cryo-EM density maps of transmembrane helices S1–S6 and the S4–S5 linker, with the atomic model fitted. Density is displayed as a transparent surface, with the backbone trace visible at the achieved resolution. **g**, Local resolution map of the TRPV4(R232C) cryo-EM density, colored from 3.0 Å (cyan) to 6.0 Å (magenta), indicating well-resolved transmembrane domains with lower resolution at peripheral regions.

**Extended Data Fig. 4.**
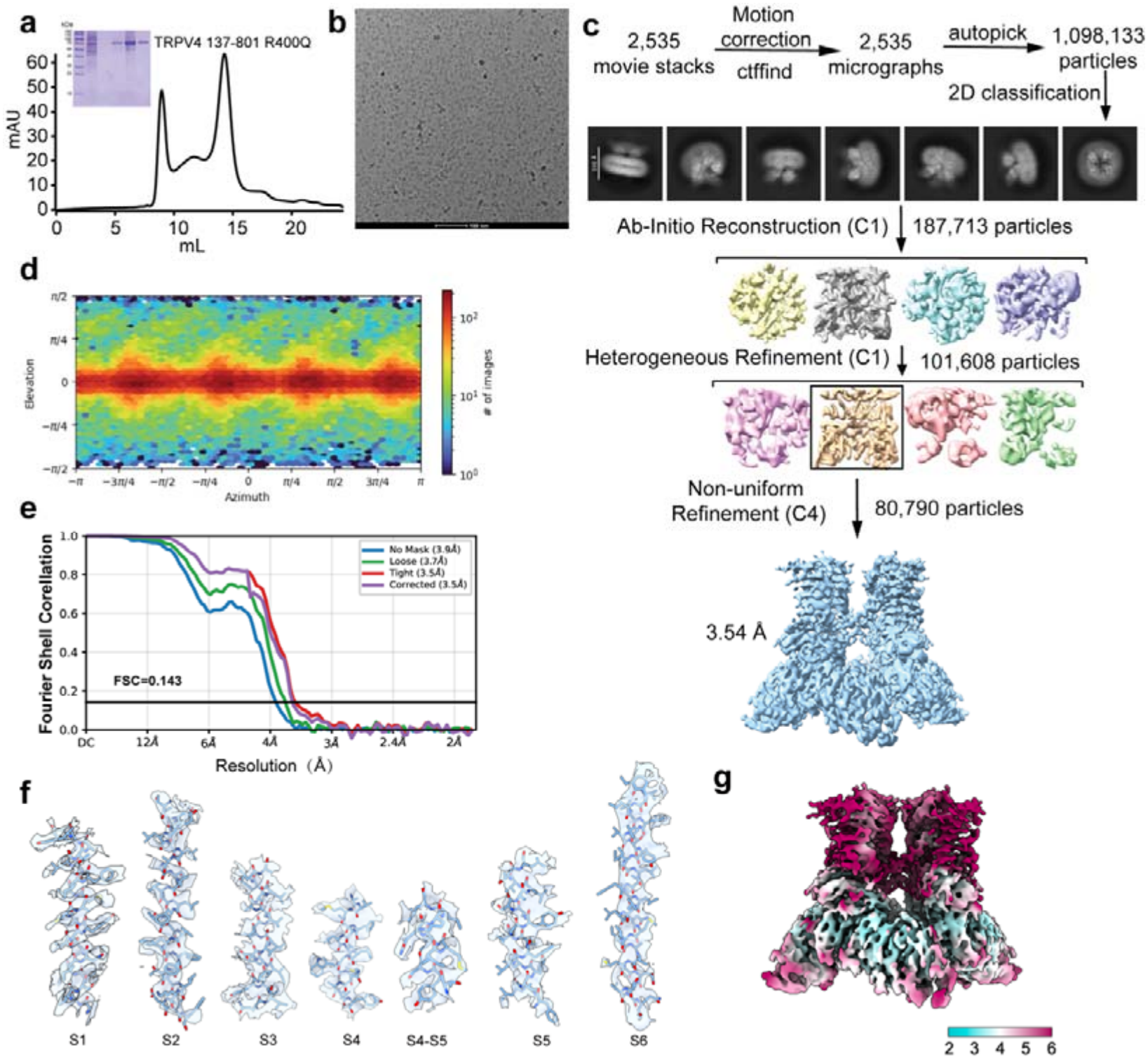
Cryo-EM data collection, processing, and map quality for TRPV4(R400Q). **a**, Size-exclusion chromatography profile of purified TRPV4(137–801, R400Q) with SDS-PAGE analysis of the peak fraction (inset), confirming protein purity and homogeneity. **b,** Representative cryo-EM micrograph. Scale bar, 100 nm. **c,** Data processing workflow. A total of 2,535 movie stacks were subjected to motion correction and CTF estimation (ctffind), yielding 2,535 micrographs. Autopicking produced 1,098,133 particles, which were subjected to 2D classification. Representative 2D class averages are shown. Ab initio reconstruction (C1 symmetry) yielded 187,713 particles across five classes, which were further sorted by heterogeneous refinement (C1), retaining 101,608 particles. Non-uniform refinement applying C4 symmetry with 80,790 particles yielded the final map at a global resolution of 3.54 Å. **d,** Angular distribution plot of particle orientations used in the final reconstruction, showing adequate coverage across all viewing angles. **e,** Gold-standard Fourier shell correlation (FSC) curves calculated with no mask (blue), loose mask (green), tight mask (red), and phase-randomization correction (purple). Global resolution was estimated at 3.5 Å at the FSC = 0.143 criterion. **f,** Representative cryo-EM density maps of transmembrane helices S1–S6 and the S4–S5 linker, with the atomic model fitted. Density is displayed as a transparent surface, with side chain features visible at the achieved resolution. **g,** Local resolution map of the TRPV4(R400Q) cryo-EM density, colored from 2 Å (cyan) to 6 Å (magenta), indicating well-resolved transmembrane and channel domains with lower resolution at peripheral regions.

**Extended Data Fig. 5.**
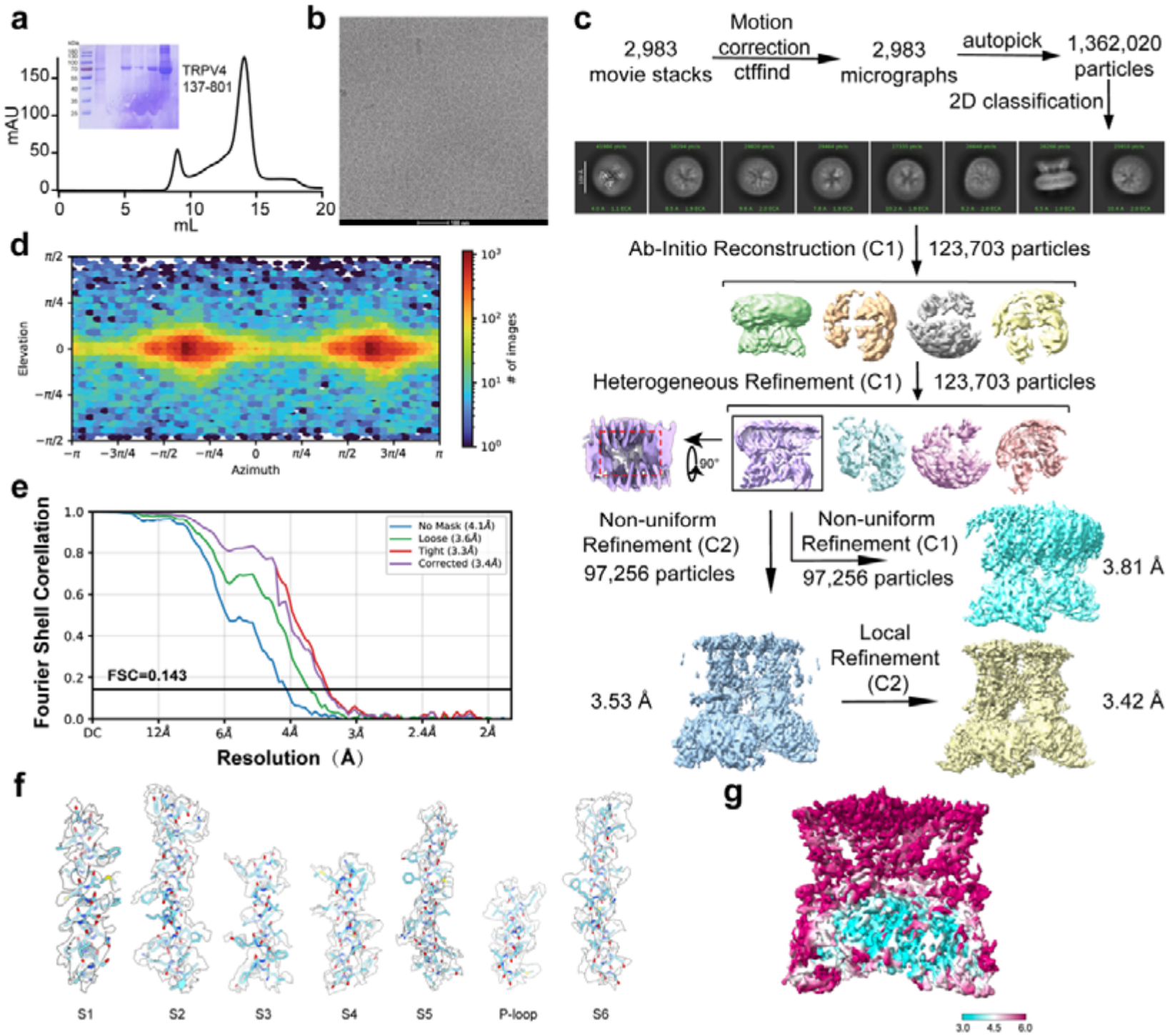
Cryo-EM data collection, processing, and map quality for the TRPV4-LPA 18:1 complex. **a**, Size-exclusion chromatography profile of purified TRPV4(137–801) with SDS-PAGE analysis of the peak fraction. **b,** Representative cryo-EM micrograph. Scale bar, 100 nm. **c,** Data processing workflow. A total of 2,983 movie stacks were subjected to motion correction and CTF estimation (ctffind), yielding 2,983 micrographs. Autopicking produced 1,362,020 particles, which were subjected to 2D classification. Representative 2D class averages are shown. Ab initio reconstruction (C1 symmetry) yielded 123,703 particles across four classes, which were further sorted by heterogeneous refinement (C1), retaining 123,703 particles. The selected subset (97,256 particles) was first subjected to non-uniform refinement without imposed symmetry (C1), yielding a 3.81 Å map that already displayed a pronounced rhomboid geometry with C2-like features; the same particle set was then refined by non-uniform refinement with C2 symmetry imposed, yielding a map at 3.53 Å, followed by local refinement (C2) to a final resolution of 3.42 Å. **d,** Angular distribution plot of particle orientations used in the final reconstruction, showing adequate coverage across all viewing angles. **e,** Gold-standard Fourier shell correlation (FSC) curves calculated with no mask (blue), loose mask (green), tight mask (red), and phase-randomization correction (purple). Global resolution was estimated at 3.4 Å at the FSC = 0.143 criterion. **f,** Representative cryo-EM density maps of transmembrane helices S1–S5, the P-loop, and S6, with the atomic model fitted. Density is displayed as a transparent surface. No interpretable ligand density for LPA 18:1 was observed in the final map. **g,** Local resolution map of the TRPV4-LPA 18:1 complex cryo-EM density, colored from 3.0 Å (cyan) to 6.0 Å (magenta), indicating well-resolved transmembrane and pore domains.

**Extended Data Fig. 6.**
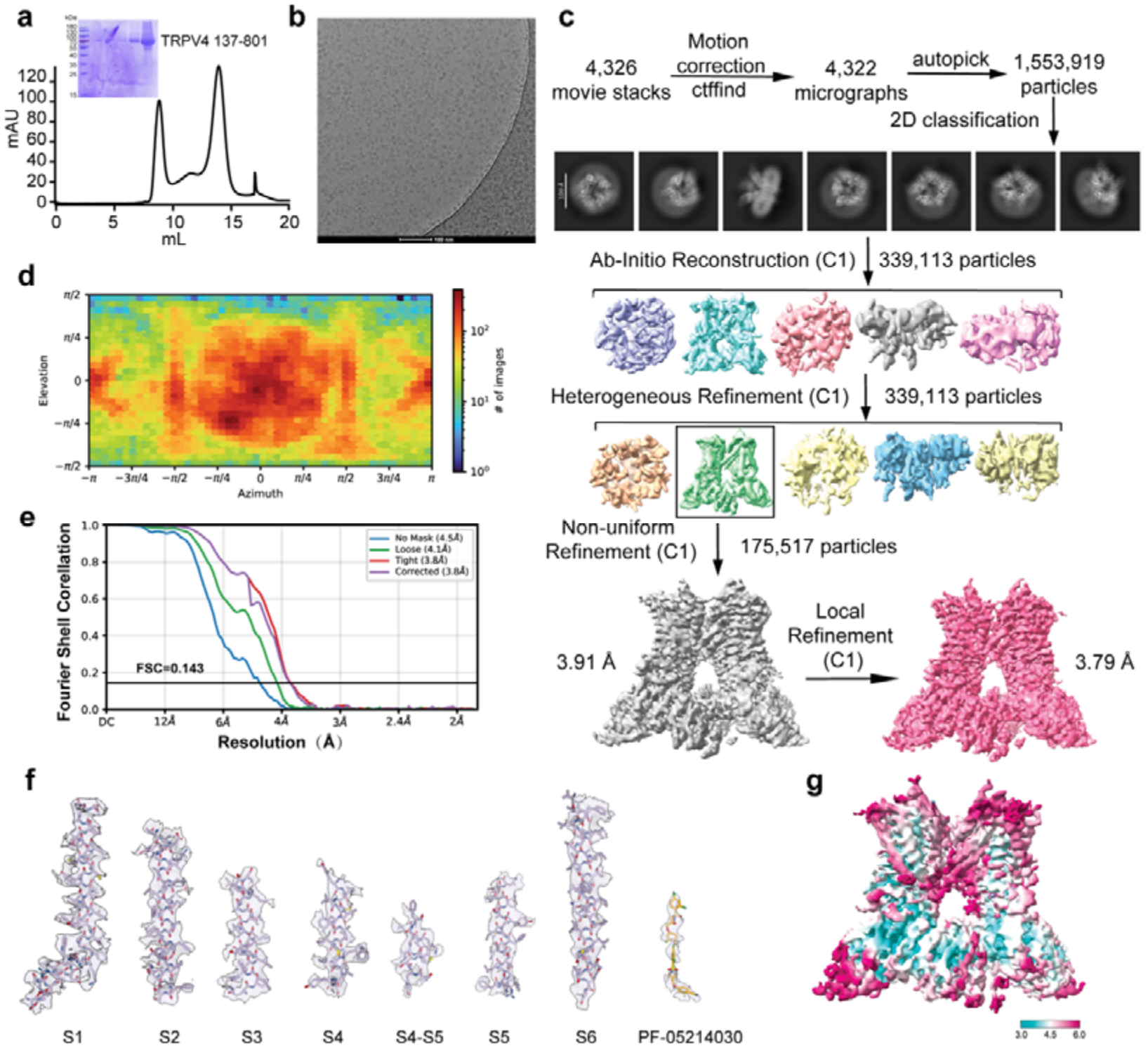
Cryo-EM data collection, processing, and map quality for the TRPV4-PF-05214030 complex. **a**, Size-exclusion chromatography profile of purified TRPV4(137–801) with SDS-PAGE analysis of the peak fraction (inset), confirming protein purity and homogeneity. **b,** Representative cryo-EM micrograph. Scale bar, 100 nm. **c,** Data processing workflow. A total of 4,326 movie stacks were subjected to motion correction and CTF estimation (ctffind), yielding 4,322 micrographs. Autopicking produced 1,553,919 particles, which were subjected to 2D classification. Representative 2D class averages are shown. Ab initio reconstruction (C1 symmetry) yielded 339,113 particles across five classes, which were further sorted by heterogeneous refinement (C1), retaining 339,113 particles. Non-uniform refinement (C1 symmetry) with 175,517 particles yielded a map at 3.91 Å, followed by local refinement (C1) to a final resolution of 3.79 Å. **d**, Angular distribution plot of particle orientations used in the final reconstruction, showing adequate coverage across all viewing angles. **e,** Gold-standard Fourier shell correlation (FSC) curves calculated with no mask (blue), loose mask (green), tight mask (red), and phase-randomization correction (purple). Global resolution was estimated at 3.8 Å at the FSC = 0.143 criterion. **f,** Representative cryo-EM density maps of transmembrane helices S1–S6, the S4–S5 linker, and the bound PF-05214030 ligand, with the atomic model fitted. Density is displayed as a transparent surface, with side chain features and ligand density visible at the achieved resolution. **g,** Local resolution map of the TRPV4–PF-05214030 complex cryo-EM density, colored from 3.0 Å (cyan) to 6.0 Å (magenta), indicating well-resolved transmembrane and ligand-binding domains with lower resolution at peripheral regions.

**Extended Data Fig. 7.**
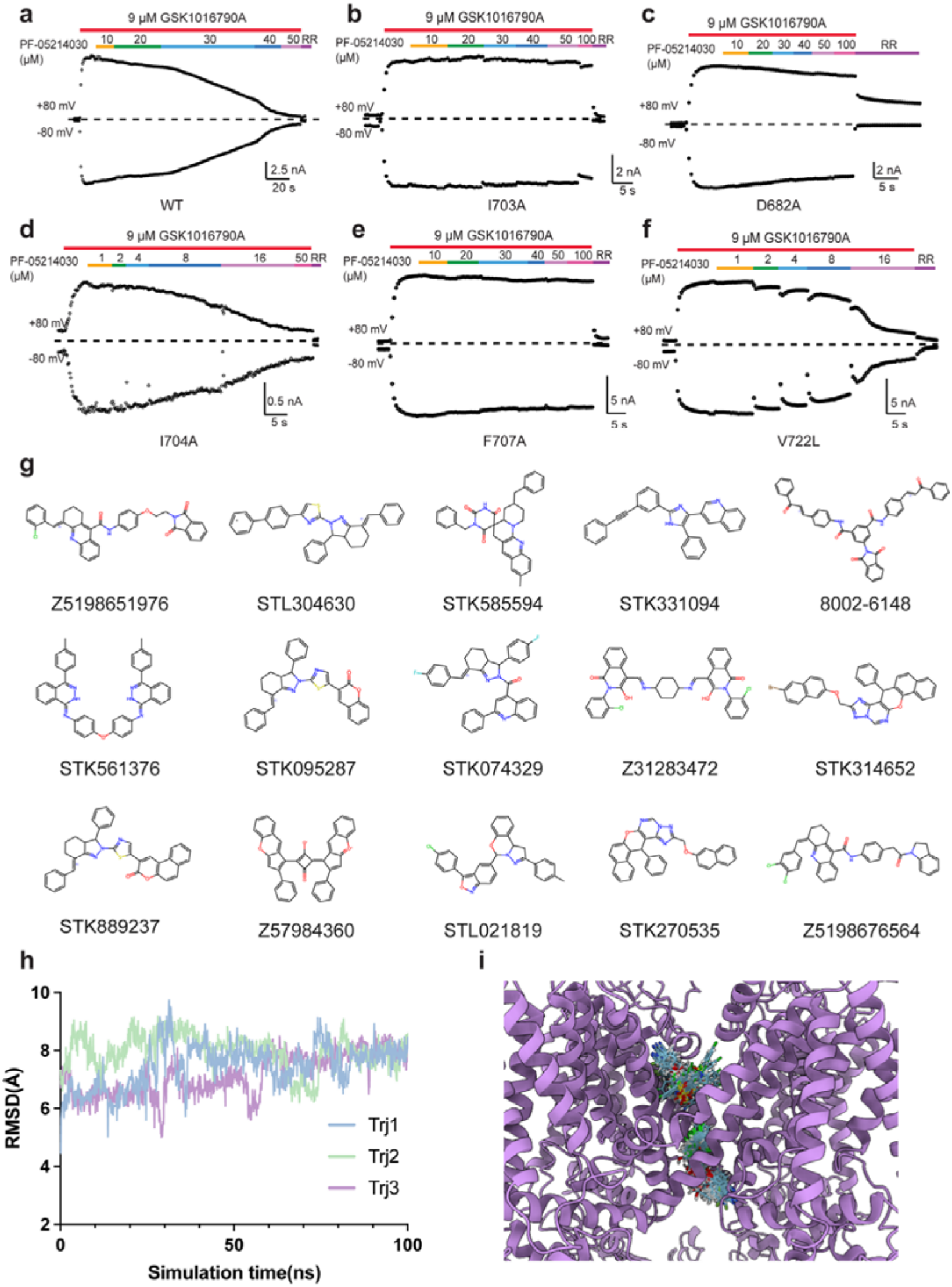
Functional characterization of TRPV4 point mutants, chemical structures of virtual screening hits, and molecular dynamics of the TRPV4–PF-05214030 complex. a-f, Representative whole-cell patch-clamp recordings of TRPV4 wild-type (WT) and indicated point mutants activated by 9 μM GSK1016790A, with increasing concentrations of PF-05214030 (PF-052) applied sequentially as labeled. Ruthenium red (RR) was applied at the end of each recording to confirm on-target currents. Currents were recorded at holding potentials of +80 mV and −80 mV. I704A (d) and V722L (f) exhibited a leftward shift in the concentration–response relationship, indicating increased sensitivity to PF-05214030 inhibition, whereas I703A (b), D682A (c), and F707A (e) showed rightward shifts relative to WT (a), indicating reduced inhibitor potency at these residues. Scale bars are indicated in each panel. g, Chemical structures of the 15 remaining hit compounds identified by virtual screening that were not shown in the main figures. Compound IDs are indicated below each structure. h, Root-mean-square deviation (RMSD) of the two PF-05214030 molecules over three independent 100-ns all-atom molecular dynamics simulations of the TRPV4–PF-05214030 complex in a lipid bilayer (Trajectories 1–3). i, Representative simulation snapshot superimposed on the cryo-EM conformation, showing that the two PF-05214030 molecules remain in the pore and retain the head-to-tail, gate-occluding arrangement (cryo-EM model, purple; simulation snapshot, sticks).

**Extended Data Fig. 8.**
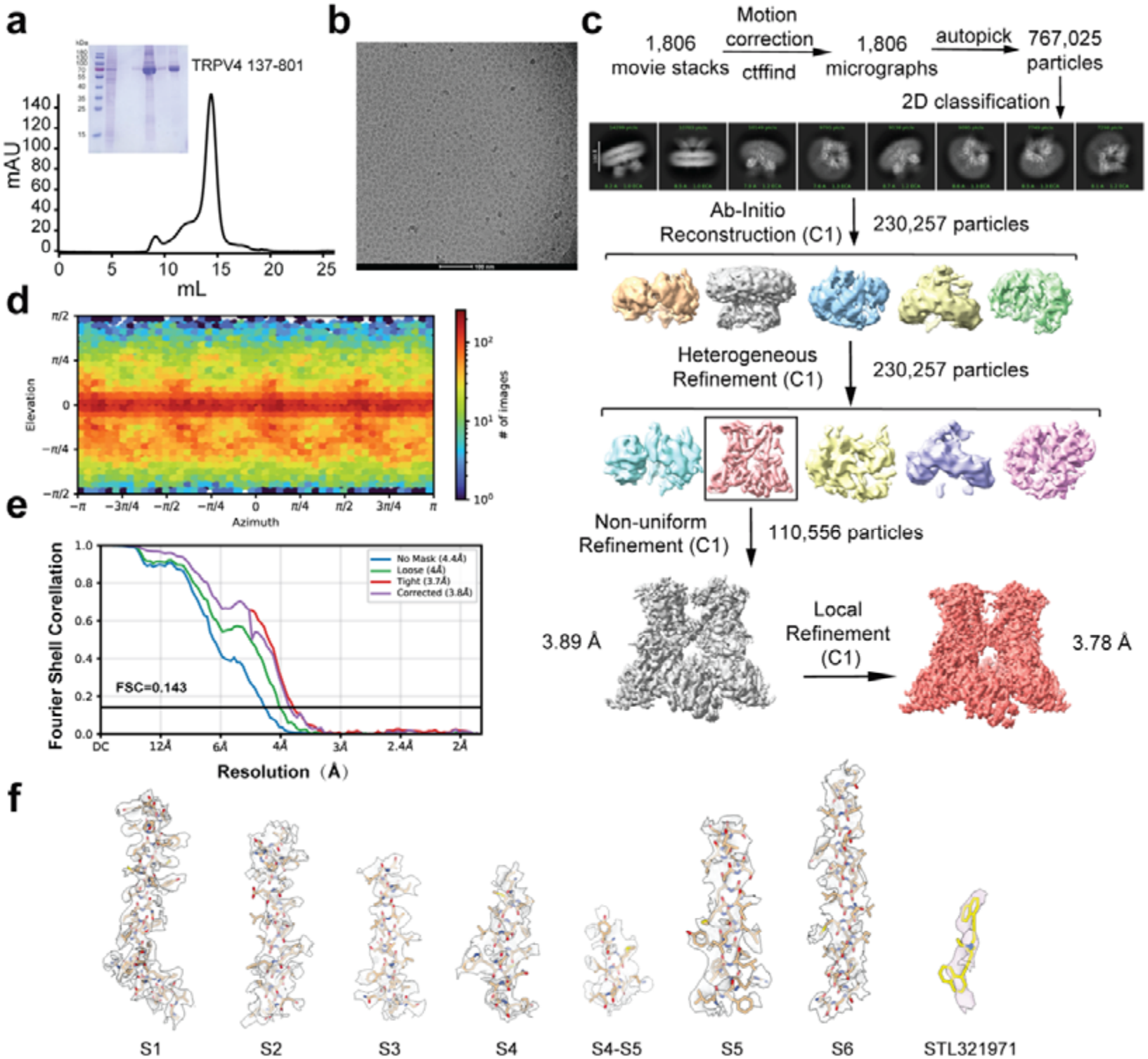
Cryo-EM data collection, processing, and map quality for the TRPV4–STL321971 complex. **a**, Size-exclusion chromatography profile of purified TRPV4(137–801) with SDS-PAGE analysis of the peak fraction (inset), confirming protein purity and homogeneity. **b**, Representative cryo-EM micrograph. Scale bar, 100 nm. **c**, Data processing workflow. A total of 1,806 movie stacks were subjected to motion correction and CTF estimation (ctffind), yielding 1,806 micrographs. Autopicking produced 767,025 particles, which were subjected to 2D classification. Representative 2D class averages are shown. Ab initio reconstruction (C1 symmetry) yielded 230,257 particles across five classes, which were further sorted by heterogeneous refinement (C1), retaining 230,257 particles. Non-uniform refinement (C1 symmetry) with 110,556 particles yielded a map at 3.89 Å, followed by local refinement (C1) to a final resolution of 3.78 Å. **d**, Angular distribution plot of particle orientations used in the final reconstruction, showing adequate coverage across all viewing angles. **e**, Gold-standard Fourier shell correlation (FSC) curves calculated with no mask (blue), loose mask (green), tight mask (red), and phase-randomization correction (purple). Global resolution was estimated at 3.8 Å at the FSC = 0.143 criterion. **f**, Representative cryo-EM density maps of transmembrane helices S1–S6, the S4–S5 linker, and the bound STL321971 ligand, with the atomic model fitted. Density is displayed as a transparent surface; STL321971 density is shown in yellow, with the ligand pose clearly resolved at the achieved resolution.

**Extended Data Fig. 9.**
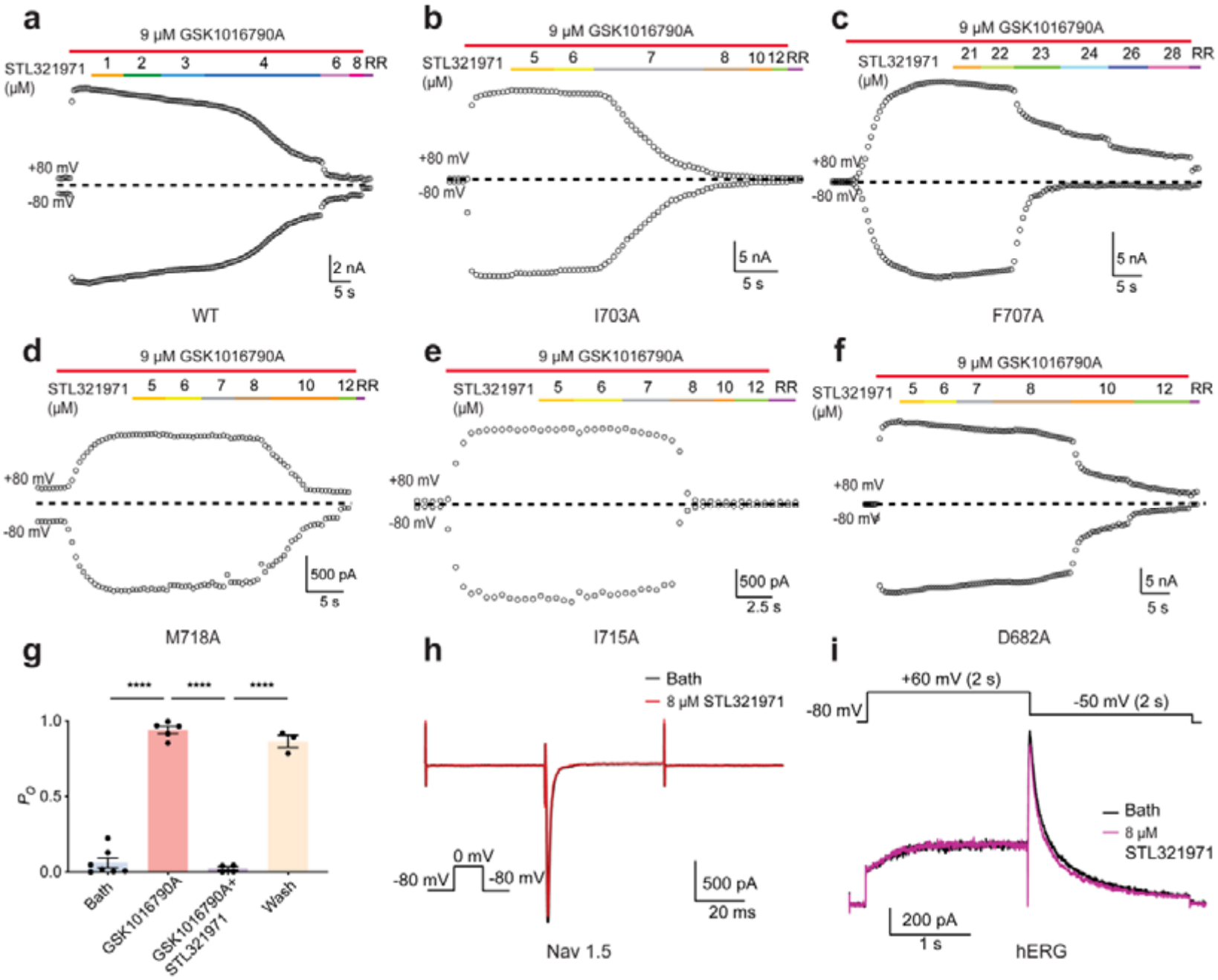
Mutagenesis mapping of the STL321971 binding site on TRPV4 and selectivity against cardiac ion channels. **a-f**, Representative whole-cell patch-clamp recordings of TRPV4 wild-type (WT) and the indicated point mutants activated by 9 _μ_M GSK1016790A, with increasing concentrations of STL321971 applied sequentially as labeled. Ruthenium red (RR) was applied at the end of each recording to confirm on-target currents. Currents were recorded at holding potentials of +80 mV and −80 mV. Point mutations were designed based on the cryo-EM structure of the TRPV4–STL321971 complex. All mutants tested — I703A **(b)**, F707A **(c)**, M718A **(d)**, I715A **(e)**, and D682A **(f)** — exhibited rightward shifts in the concentration–response relationship relative to WT **(a)**, indicating that these residues contribute to STL321971 binding and that their substitution reduces inhibitor potency. Scale bars are indicated in each panel. **g,** Single-channel open probability (*P_o_*) of wild-type TRPV4 in cell-attached patches under the indicated conditions, quantified from recordings as in Fig. 3f. GSK1016790A (9 μM) markedly increased *P_o_*; addition of STL321971 (6 μM) nearly abolished channel activity, and *P_o_* recovered after washout of STL321971 (with GSK1016790A remaining), confirming reversible pore blockade at the single-channel level. Each data point represents an individual patch; bars show means ± s.e.m. (n = 4-7 patches per condition). *\*\*\*\*P* < 0.0001 comparisons among the first three conditions were assessed by one-way ANOVA, and the washout condition was compared with GSK1016790A + STL321971 by two-tailed Student’s t test. **h,** Representative whole-cell current traces of Nav1.5 recorded using a standard voltage-step protocol (−80 mV holding potential, step to 0 mV, return to −80 mV) in the absence (black) or presence (red) of 8 μM STL321971. No significant inhibition of Nav1.5 current amplitude was observed. n = 4 patches per condition. **i,** Representative whole-cell current traces of hERG recorded using a standard activation–tail current protocol (−80 mV holding potential, step to +60 mV for 2 s, step to −50 mV for 2 s) in the absence (black) or presence (pink) of 8 μM STL321971. No significant inhibition of hERG tail current was observed. Together, h and i demonstrate that STL321971 does not inhibit major cardiac ion channels at pharmacologically relevant concentrations, supporting its selectivity and cardiac safety profile. n = 4 patches per condition.

**Extended Data Fig. 10.**
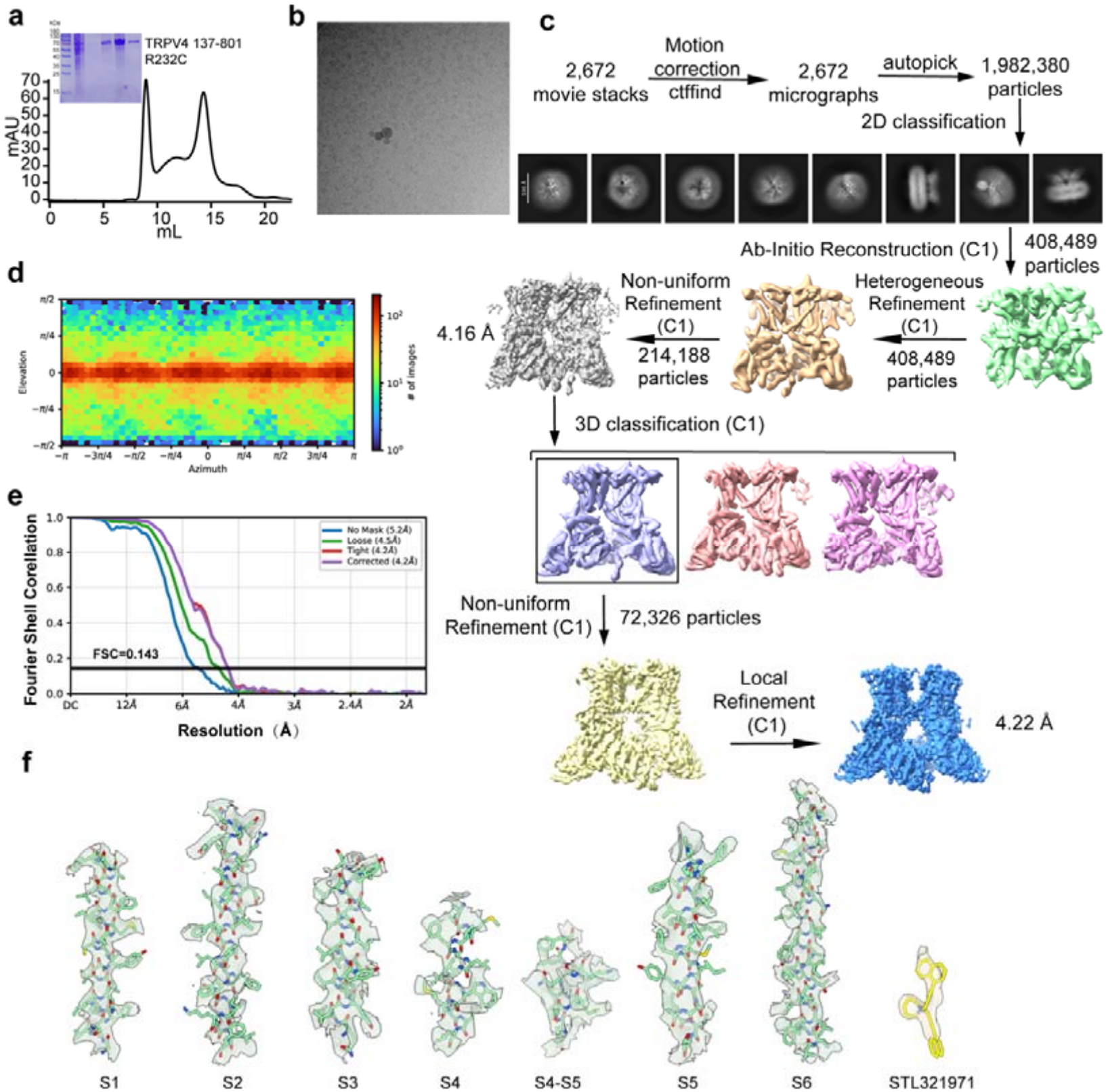
Cryo-EM data collection, processing, and map quality for the TRPV4(R232C)-STL321971 complex. **a**, Size-exclusion chromatography profile of purified TRPV4(137–801, R232C) with SDS-PAGE analysis of the peak fraction (inset), confirming protein purity and homogeneity. **b,** Representative cryo-EM micrograph. Scale bar, 100 nm. **c**, Data processing workflow. A total of 2,672 movie stacks were subjected to motion correction and CTF estimation (ctffind), yielding 2,672 micrographs. Autopicking produced 1,982,380 particles, which were subjected to 2D classification. Representative 2D class averages are shown. Ab initio reconstruction (C1 symmetry) yielded 408,489 particles, which were subjected to heterogeneous refinement (C1), retaining 408,489 particles. Non-uniform refinement (C1) of 214,188 particles yielded a preliminary map at 4.16 Å. This map was subsequently used as input for 3D classification (C1), which identified a structurally homogeneous subset of 72,326 particles. These particles were subjected to a second round of non-uniform refinement (C1) to yield a map at 4.11 Å, followed by local refinement (C1) to a final resolution of 4.22 Å. **d,** Angular distribution plot of particle orientations used in the final reconstruction, showing adequate coverage across all viewing angles. **e,** Gold-standard Fourier shell correlation (FSC) curves calculated with no mask (blue), loose mask (green), tight mask (red), and phase-randomization correction (purple). Global resolution was estimated at 4.2 Å at the FSC = 0.143 criterion. **f,** Representative cryo-EM density maps of transmembrane helices S1–S6, the S4–S5 linker, and the bound STL321971 ligand, with the atomic model fitted. Density is displayed as a transparent surface; STL321971 density is shown in yellow, confirming ligand occupancy in the TRPV4(R232C) mutant background.

**Extended Data Fig. 11.**
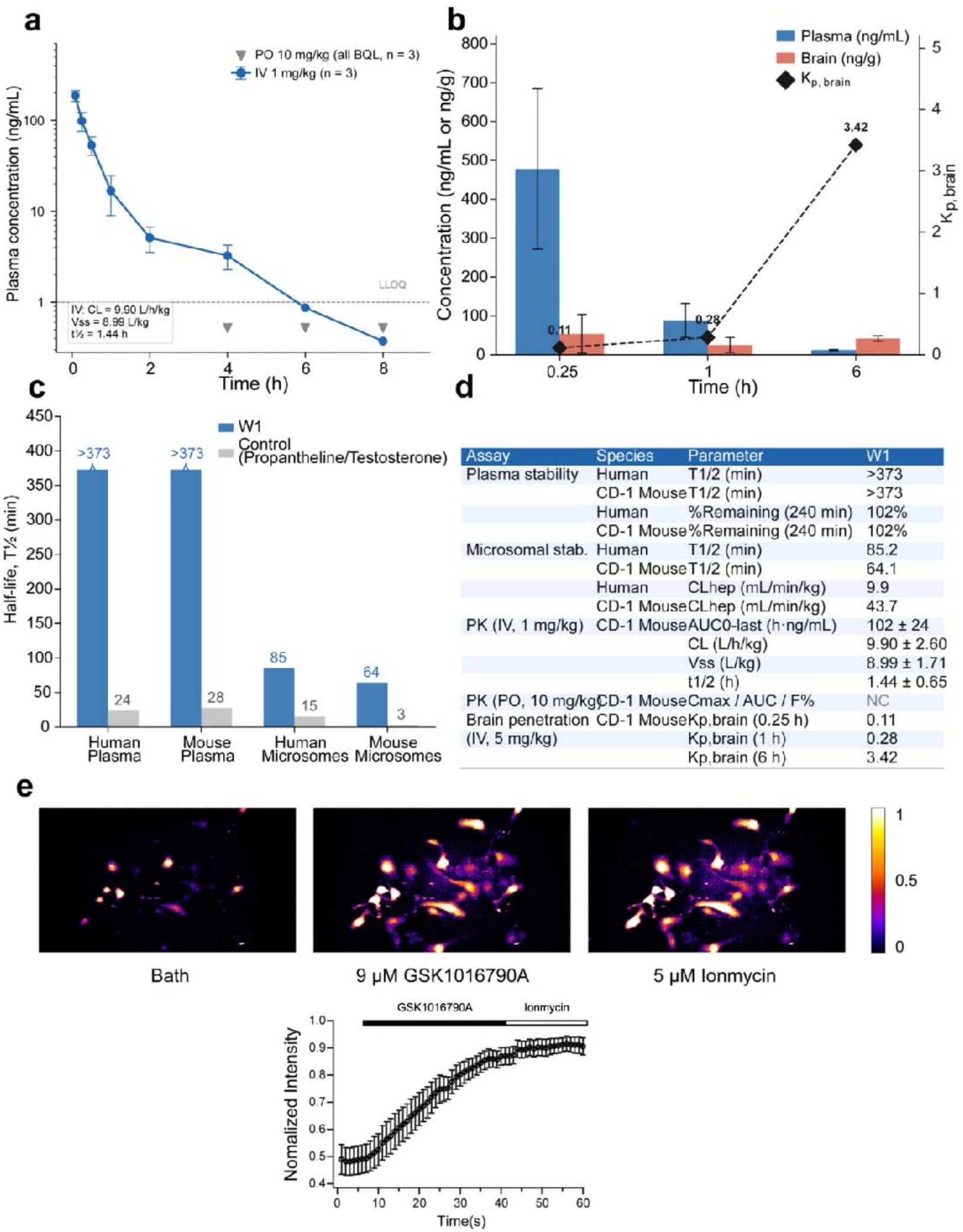
Pharmacokinetic properties of STL321971 and endogenous TRPV4 expression in immortalized human alveolar type II epithelial cells. a, Plasma concentration–time profile of STL321971 following intravenous (IV) administration at 1 mg/kg (n = 3) in CD-1 mice. Oral administration (PO) at 10 mg/kg resulted in all time points below the lower limit of quantification (BQL; n = 3, indicated by inverted triangles). Key PK parameters derived from IV data are shown (CL = 9.90 L/h/kg; Vss = 8.99 L/kg; t½ = 1.44 h). b, Brain penetration of STL321971 following IV administration at 5 mg/kg in CD-1 mice. Plasma concentrations (ng/mL, blue) and brain concentrations (ng/g, red) are shown at 0.25, 1, and 6 h post-dose. The brain-to-plasma ratio (Kp,brain, black diamonds) increased over time, reaching 3.42 at 6 h, indicating progressive CNS accumulation. c, Plasma and microsomal metabolic stability of STL321971 (W1, blue) compared to reference controls (propantheline/testosterone, grey). Half-lives exceeding 373 min were observed in both human and mouse plasma, with microsomal half-lives of 85 min (human) and 64 min (mouse), indicating favorable metabolic stability. d, Summary table of *in vitro* and *in vivo* pharmacokinetic parameters for STL321971 (W1), including plasma stability, microsomal stability, IV and PO pharmacokinetics, and brain penetration in CD-1 mice. NC, not calculable. e, Calcium imaging of immortalized human alveolar type II (ATII) epithelial cells loaded with the fluorescent calcium indicator Fluo-4. Representative pseudocolor images show intracellular calcium levels under basal conditions (Bath), following application of the TRPV4 agonist GSK1016790A (9 μM), and after subsequent application of ionomycin (5 μM) to elicit maximal calcium response. The fluorescence intensity scale (0–1, normalized) is shown at right. The time course of normalized Fluo-4 fluorescence intensity (mean ± s.e.m.) is shown below, demonstrating robust calcium influx upon GSK1016790A stimulation, confirming endogenous TRPV4 expression and functional activity in immortalized human ATII cells.

---

**Table S1.**
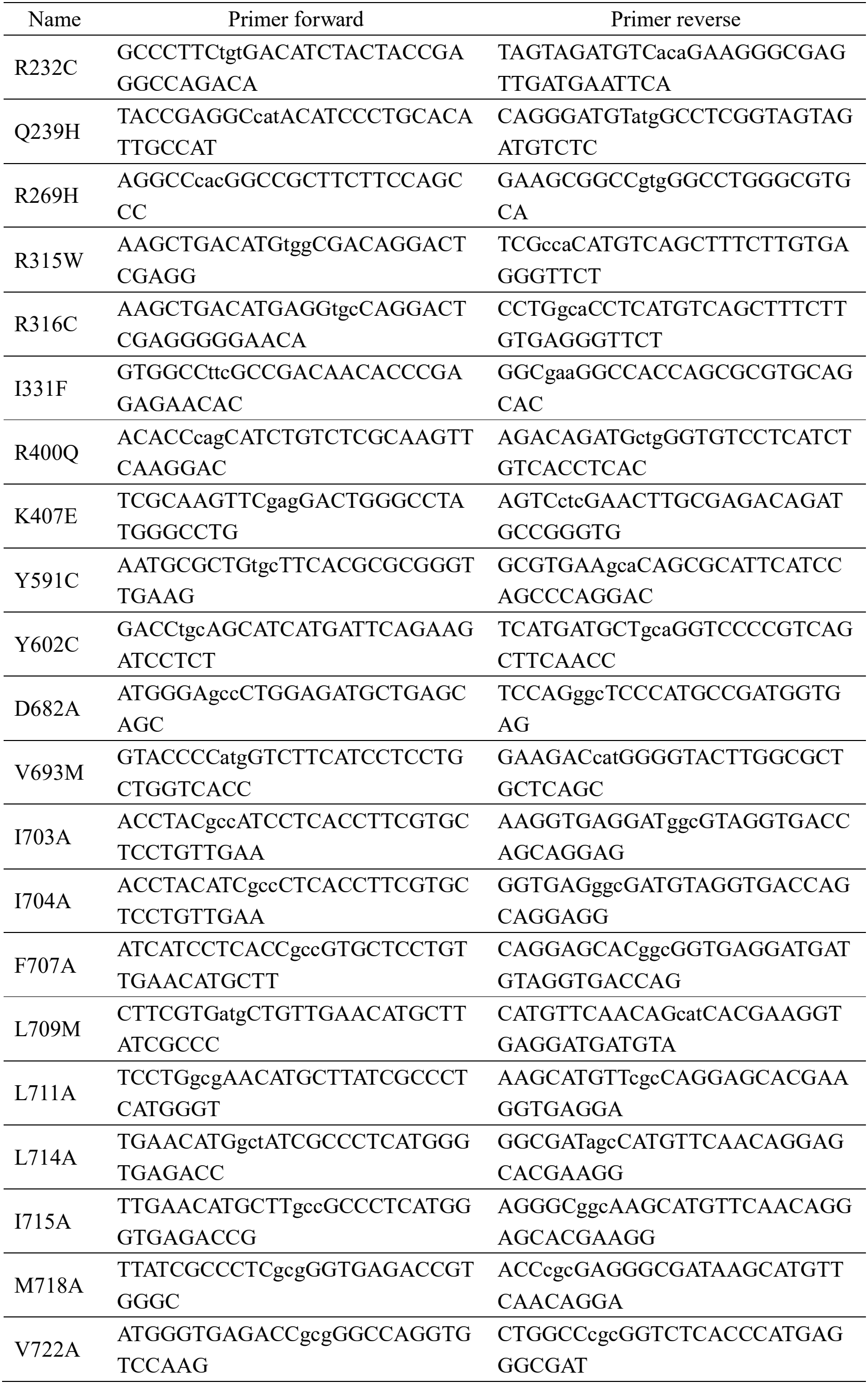
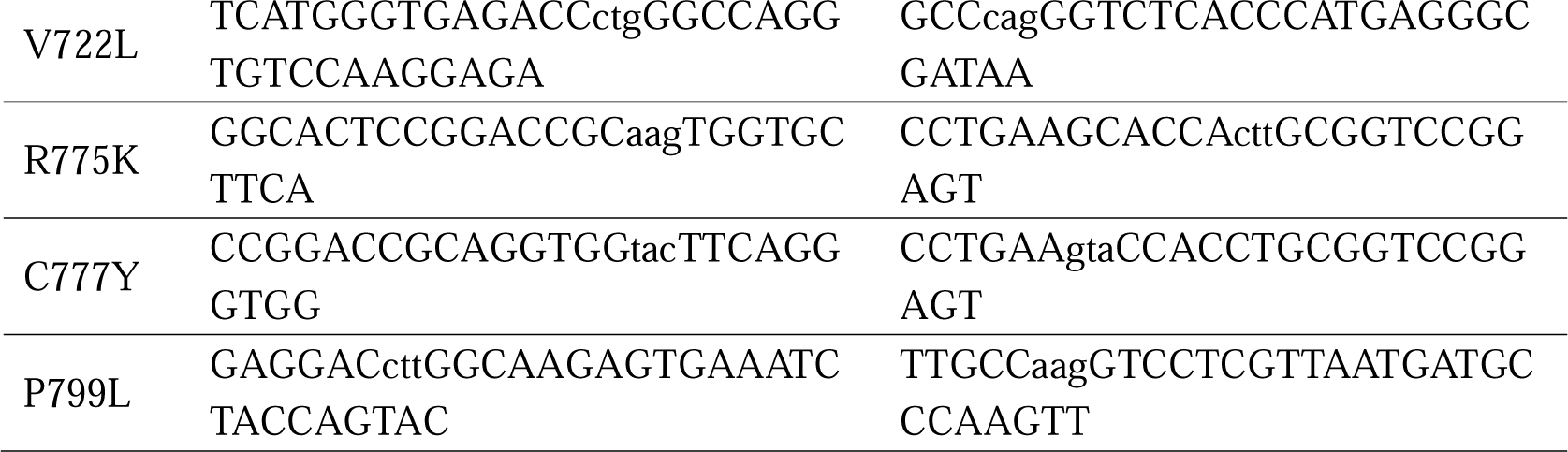
Primers utilized to generate site mutations.

**Table S2.** Cryo-EM data collection, refinement and validation statistics.

|  | mTRPV4<br>R232C | mTRPV4<br>R269H | mTRPV4<br>R400Q | mTRPV4<br>STL321971 | mTRPV4<br>PF-05214030 | mTRPV4<br>LPA 18:1 | mTRPV4<br>R232C-STL321971 |
|---|---|---|---|---|---|---|---|
| **Data collection and processing** |  |  |  |  |  |  |  |
| Microscope | FEI Titan Krios | FEI Titan Krios | FEI Titan Krios | FEI Titan Krios | FEI Titan Krios | FEI Titan Krios | FEI Titan Krios |
| Voltage (kV) | 300 | 300 | 300 | 300 | 300 | 300 | 300 |
| Camera | Falcon4 detector | Falcon4 detector | Falcon4 detector | Falcon4 detector | Falcon4 detector | Falcon4 detector | Falcon4 detector |
| Magnification | 140,000× | 140,000× | 140,000× | 140,000× | 140,000× | 140,000× | 140,000× |
| Electron exposure (e<sup>-</sup>/Å<sup>2</sup>) | ~52 | ~52 | ~52 | ~52 | ~52 | ~52 | ~52 |
| Defocus range (μm) | –0.8 to –1.6 | –0.8 to –1.6 | –0.8 to –1.6 | –0.8 to –1.6 | –0.8 to –1.6 | –0.8 to –1.6 | –0.8 to –1.6 |
| Pixel size (Å) | 0.93 | 0.93 | 0.93 | 0.93 | 0.93 | 0.93 | 0.93 |
| Symmetry imposed | *C2* | *C2* | *C4* | *C1* | *C1* | *C2* | *C1* |
| Micrographs (no.) | 3,656 | 2,541 | 2,535 | 1,806 | 4,326 | 2,983 | 2,672 |
| Initial particle images (no.) | 1,135,987 | 1,282,056 | 1,098,133 | 767,025 | 1,553,919 | 1,362,020 | 1,982,380 |
| Final particle images (no.) | 123,086 | 110,588 | 80,790 | 110,556 | 175,517 | 97,256 | 72,326 |
| Map resolution (Å) | 4.08 | 3.75 | 3.54 | 3.78 | 3.79 | 3.42 | 4.22 |
| FSC threshold | 0.143 | 0.143 | 0.143 | 0.143 | 0.143 | 0.143 | 0.143 |
| **Refinement** |  |  |  |  |  |  |  |
| Initial model used (PDB code) | 8J1D | 8J1D | 8J1D | 8J1D | 8J1D | 8J1D | 8J1D |
| Model resolution (Å) | 4.2 | 4.0 | 3.8 | 3.9 | 4.0 | 3.7 | 4.2 |
| FSC threshold | 0.5 | 0.5 | 0.5 | 0.5 | 0.5 | 0.5 | 0.5 |
| Map sharpening B factor (Å<sup>2</sup>) | -147.0 | -125.5 | -121.1 | -185.0 | -133.5 | -91.6 | -147.0 |
| Model composition |  |  |  |  |  |  |  |
| Non-hydrogen atoms | 19,934 | 18,854 | 19,692 | 20,236 | 20,133 | 18,400 | 20,090 |
| Protein residues | 2,480 | 2,380 | 2,444 | 2,516 | 2,510 | 2,328 | 2,496 |
| Ligands | 0 | 0 | 0 | 1 | 2 | 0 | 1 |
| *B* factors (Å<sup>2</sup>) |  |  |  |  |  |  |  |
| Protein | 141.27 | 116.90 | 93.76 | 109.69 | 117.25 | 118.48 | 119.68 |
| Ligand |  |  |  | 145.51 | 164.36 |  | 151.83 |
| R.m.s. deviations |  |  |  |  |  |  |  |
| Bond lengths (Å) | 0.003 | 0.003 | 0.002 | 0.003 | 0.004 | 0.003 | 0.003 |
| Bond angles (°) | 0.588 | 0.880 | 0.504 | 0.606 | 0.613 | 0.564 | 0.569 |
| Validation |  |  |  |  |  |  |  |
| MolProbity score | 1.69 | 1.90 | 1.42 | 1.92 | 2.18 | 1.91 | 1.64 |
| Clashscore | 14 | 17 | 8 | 10 | 16 | 15 | 11 |
| Poor rotamers (%) | 0.00 | 1.99 | 0.46 | 3.82 | 4.62 | 2.44 | 0.00 |
| Ramachandran plot |  |  |  |  |  |  |  |
| Favored (%) | 86.80 | 87.66 | 90.42 | 89.68 | 85.96 | 90.00 | 87.25 |
| Allowed (%) | 13.04 | 12.25 | 9.58 | 10.12 | 13.64 | 9.91 | 12.51 |
| Disallowed (%) | 0.16 | 0.09 | 0.00 | 0.20 | 0.40 | 0.09 | 0.24 |

**Table S3.**
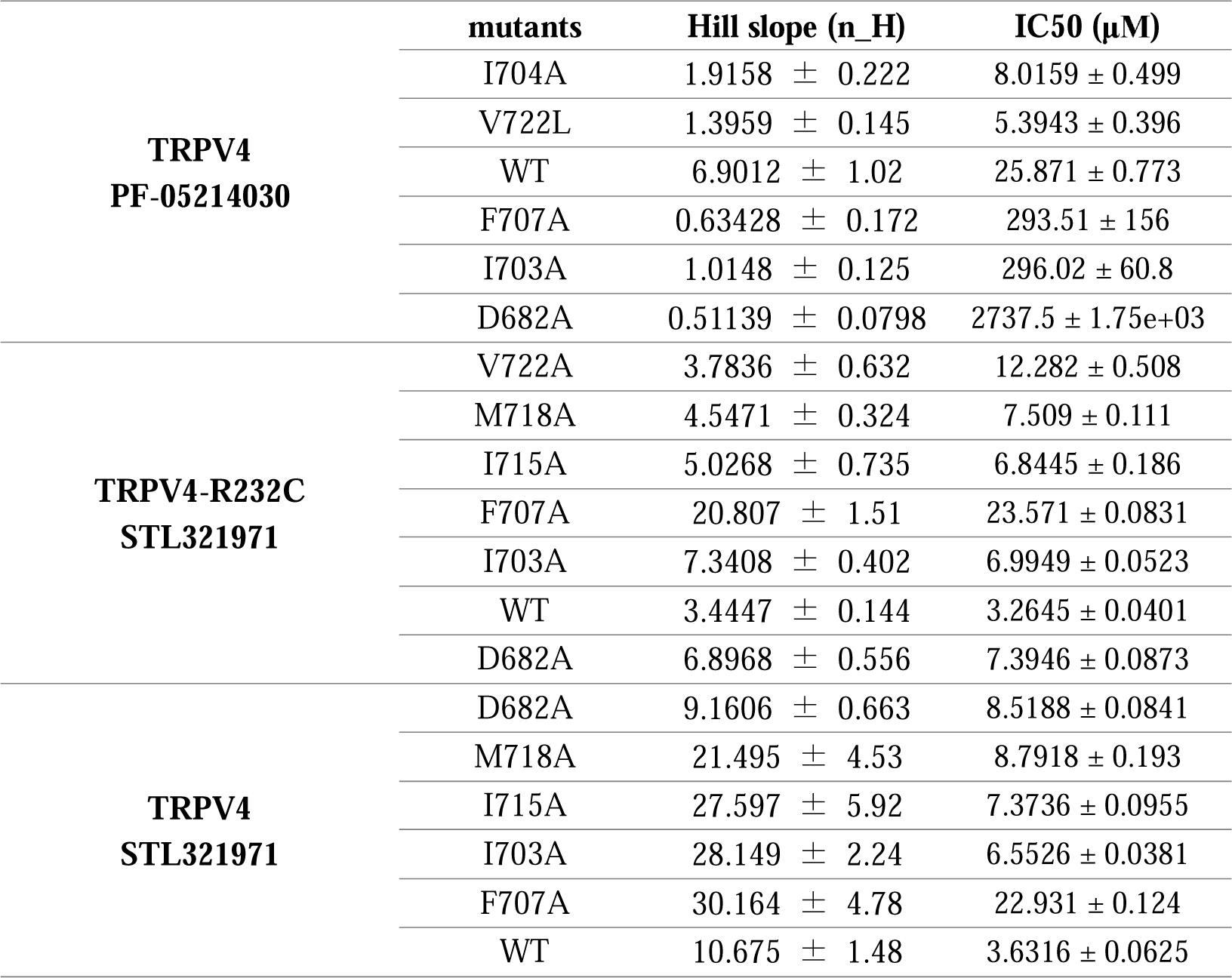
Concentration–response parameters (IC values and Hill slopes, n_H) for inhibition of TRPV4 WT and pore mutants by PF-05214030 and STL321971.

**Table S4.** Inter-protomer Cα–Cα distances and aspect ratios measured in bottom view at a fixed ARD anchor residue.

| **ARD** |  |  |  |  |
|  | Atom 1 | Atom 2 | Distance | Ratio |
|---|---|---|---|---|
| **R269H** | A THR 220 CA | D THR 220 CA | 81.442 Å | 0.94 |
|  | A THR 220 CA | C THR 220 CA | 86.560 Å |  |
| **R232C** | A THR 175 CA | B THR 175 CA | 92.172 Å | 0.95 |
|  | B THR 175 CA | C THR 175 CA | 96.830 Å |  |
| **TRPV4-LPA 18:1** | A THR 220 CA | D THR 220 CA | 73.259 Å | 0.83 |
|  | A THR 220 CA | C THR 220 CA | 88.584 Å |  |
| **R400Q** | B THR 175 CA | C THR 175 CA | 97.754 Å | 1 |
|  | C THR 175 CA | D THR 175 CA | 97.754 Å |  |
| **R232C-STL321971** | A THR 175 CA | D THR 175 CA | 97.530 Å | 0.99 |
|  | B THR 175 CA | A THR 175 CA | 98.647 Å |  |
| **mTRPV4 apo (8J1D)** | A THR 175 CA | D THR 175 CA | 97.041 Å | 1 |
|  | C THR 175 CA | D THR 175 CA | 97.041 Å |  |
| **hTRPV4 apo (8T1B)** | A THR 175 CA | D THR 175 CA | 98.064 Å | 1 |
|  | B THR 175 CA | A THR 175 CA | 98.365 Å |  |
| **hTRPV4 apo (8FC9)** | B THR 175 CA | A THR 175 CA | 101.923 Å | 0.99 |
|  | A THR 175 CA | C THR 175 CA | 102.466 Å |  |

**Table S5.**
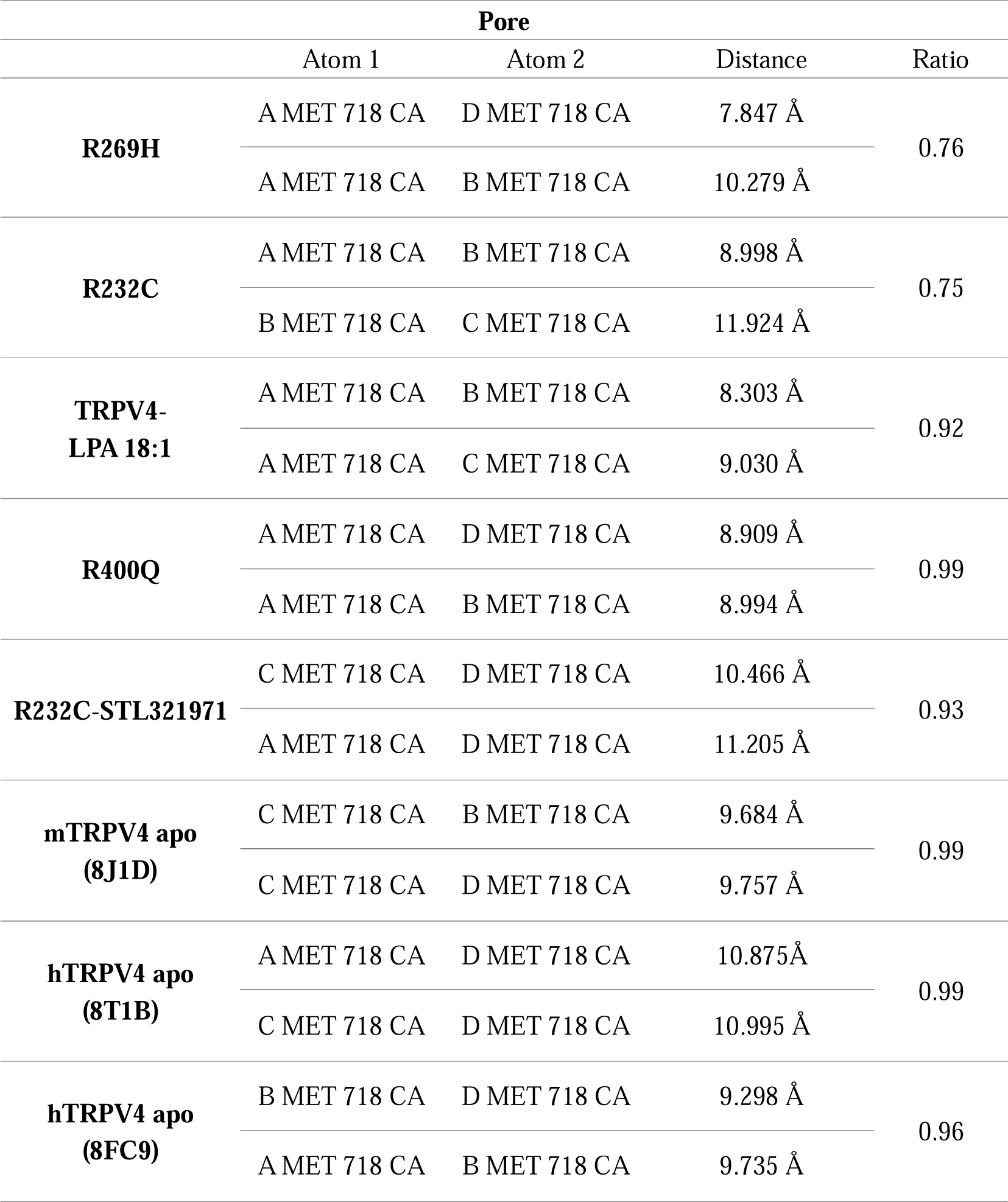
Inter-protomer Cα–Cα distances and aspect ratios measured at a fixed pore anchor residue.

|  | **Pore** |  |  |  |
|  | Atom 1 | Atom 2 | Distance | Ratio |
|---|---|---|---|---|
| **R269H** | A MET 718 CA | D MET 718 CA | 7.847 Å | 0.76 |
|  | A MET 718 CA | B MET 718 CA | 10.279 Å |  |
| **R232C** | A MET 718 CA | B MET 718 CA | 8.998 Å | 0.75 |
|  | B MET 718 CA | C MET 718 CA | 11.924 Å |  |
| **TRPV4-LPA 18:1** | A MET 718 CA | B MET 718 CA | 8.303 Å | 0.92 |
|  | A MET 718 CA | C MET 718 CA | 9.030 Å |  |
| **R400Q** | A MET 718 CA | D MET 718 CA | 8.909 Å | 0.99 |
|  | A MET 718 CA | B MET 718 CA | 8.994 Å |  |
| **R232C-STL321971** | C MET 718 CA | D MET 718 CA | 10.466 Å | 0.93 |
|  | A MET 718 CA | D MET 718 CA | 11.205 Å |  |
| **mTRPV4 apo (8J1D)** | C MET 718 CA | B MET 718 CA | 9.684 Å | 0.99 |
|  | C MET 718 CA | D MET 718 CA | 9.757 Å |  |
| **hTRPV4 apo (8T1B)** | A MET 718 CA | D MET 718 CA | 10.875Å | 0.99 |
|  | C MET 718 CA | D MET 718 CA | 10.995 Å |  |
| **hTRPV4 apo (8FC9)** | B MET 718 CA | D MET 718 CA | 9.298 Å | 0.96 |
|  | A MET 718 CA | B MET 718 CA | 9.735 Å |  |

**Table S6.** Inter-protomer Cα–Cα distances and aspect ratios measured in top view at a fixed TMD anchor residue.

| **TMD** |  |  |  |  |
|  | Atom 1 | Atom 2 | Distance | Ratio |
|---|---|---|---|---|
| **R269H** | A THR 504 CA | C THR 504 CA | 54.323 Å | 0.75 |
|  | D THR 504 CA | A THR 504 CA | 72.724 Å |  |
| **R232C** | B THR 504 CA | C THR 504 CA | 66.747 Å | 0.97 |
|  | B THR 504 CA | A THR 504 CA | 68.728 Å |  |
| **TRPV4-LPA 18:1** | B THR 504 CA | D THR 504 CA | 52.026 Å | 0.74 |
|  | B THR 504 CA | C THR 504 CA | 70.212 Å |  |
| **R400Q** | B THR 504 CA | A THR 504 CA | 69.483 Å | 1 |
|  | D THR 504 CA | A THR 504 CA | 69.606 Å |  |
| **R232C-STL321971** | D THR 504 CA | C THR 504 CA | 68.887 Å | 0.99 |
|  | B THR 504 CA | C THR 504 CA | 69.279 Å |  |
| **mTRPV4 apo (8J1D)** | D THR 504 CA | C THR 504 CA | 68.713 Å | 1 |
|  | B THR 504 CA | C THR 504 CA | 68.731 Å |  |
| **hTRPV4 apo (8T1B)** | D THR 504 CA | C THR 504 CA | 63.120 Å | 1 |
|  | B THR 504 CA | C THR 504 CA | 63.174 Å |  |
| **hTRPV4 apo (8FC9)** | D ASP 507 CA | C ASP 507 CA | 61.789 Å | 0.98 |
|  | D ASP 507 CA | B ASP 507 CA | 63.107 Å |  |

